# BEM-FMM Python: A portable open source software library and toolkit for quasi-static bioelectromagnetic modeling and neuromodulation

**DOI:** 10.64898/2026.12.18.775291

**Authors:** Shawn Pande, Derek A. Drumm, William A. Wartman, Dexuan Tang, Gregory M. Noetscher, Aapo Nummenmaa, Sergey N. Makaroff, Guillermo Núñez Ponasso

## Abstract

Both neuromodulation and source localization of neurophysiological recordings rely on fast, high-resolution solutions of the quasi-static Maxwell equations in individualized head models. We present BEM-FMM Python, an open-source package for modeling transcranial magnetic and electric stimulation (TMS and TES) with the boundary element fast multipole method (BEM-FMM). It combines a Python library, a graphical interface, and a companion C library parallelized with OpenMP, with Python and MATLAB wrappers. The package supports nested and non-nested multi-tissue models, TMS coils (built-in or user-defined) with Litz or non-uniform windings, and arbitrarily many independently driven TES electrodes of customizable shapes. Models can be set up and computed on different platforms, including HPC clusters. On a 40-tissue head model, the solver converged to a residual below 10^*−*5^ in about 2 minutes on a laptop workstation. BEM-FMM Python makes high-resolution BEM-FMM modeling available through a graphical interface and, for developers, as a scriptable library on Windows, macOS and Linux.

## Introduction

Neuromodulation is a well-established treatment approach for neurological and psychiatric disorders [11, 46, 23] and, in its non-invasive modalities, an important tool in basic neuroscience research [38]. Dosimetry in neuromodulation typically consists of the calculation of the position and intensity of stimulation devices required to achieve a desired field magnitude on a particular region or regions of the brain, while minimizing the field magnitudes in other areas. Accurate dosimetry in both invasive neuromodulation, such as deep brain stimulation (DBS), and non-invasive neuromodulation, such as transcranial electric stimulation (TES) or transcranial magnetic stimulation (TMS), relies on the calculation of the electric and magnetic fields produced by an arrangement of stimulation devices in an anatomically realistic volume conduction model obtained from a segmentation of an individual’s magnetic resonance imaging (MRI) data. In bioelectromagnetic applications, such a calculation is carried out by numerically solving the quasi-static formulation of the Maxwell equations [4, 37]. The applications of such solvers are not limited to neuromodulation in the brain: they can also be used for targets in the spinal cord and peripheral nerves [47, 9, 7]. Additionally, by reciprocity, these solvers can be applied to the forward problems of electroencephalography (EEG) and magnetoencephalography (MEG), which are a key component of source localization pipelines [25, 35, 13, 34]. These pipelines have important applications in presurgical evaluation of drug-resistant epilepsy [5, 14], functional mapping [29, 18], and brain-computer interfaces [32].

The majority of open-source packages for individualized head modeling in neuromodulation, such as SimNIBS [44, 41], ROAST [24], or OpenMEEG [21], as well as commercial packages, such as Sim4Life [30, 49], employ the classical boundary element method (BEM) or the finite element method (FEM). The boundary element fast multipole method (BEM-FMM) [27] is a more recent modeling approach which combines the charge-based formulation of the boundary element method [2] with the fast multipole method [22]. The fact that the matrixless BEM-FMM avoids the dense matrices of BEM and the volumetric elements of FEM gives it a unique advantage in very large and complex meshes like those of neuronal arbors in mice and humans [40, 31]. In an independent paper comparing TMS modeling methodologies [20], the authors found that BEM-FMM with zeroth-order basis functions was the method of highest accuracy that they could employ within their computational limitations, and therefore used it as their gold standard to benchmark other methods.

BEM-FMM Python builds on earlier MATLAB toolkits for TMS [28] and TES [26], and unifies both modalities in a single cross-platform package with a graphical interface, a standalone library and a companion C library for nearfield integrals. Since the solver can be used as a library, it can be called repeatedly from scripts and applied to workflows requiring many forward solutions, such as uncertainty quantification of tissue conductivities [19, 41] and the iterative design of stimulation hardware [10, 43]. The same quasi-static formulation also underlies the forward problems of electro- and magneto-cardiography [2]. We release the package as open source to make high-resolution BEM-FMM modeling accessible to clinicians, neuroscientists, and methods developers. This note describes its design, main features and performance.

### BEM-FMM Theory

The integral equation

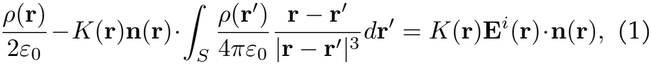

is used to find the equilibrium surface charge density *ρ* on the surfaces of discontinuity *S* with piecewise homogeneous constant conductivity *σ*. The term *K* = (*σ*_*−*_ *− σ*_+_)*/*(*σ*_*−*_ + *σ*_+_) is the electric conductivity contrast on *S*, **n** is the normal vector on *S* and **E**^*i*^ is a prescribed incident field without singularities on *S*. Using the Galerkin method with zeroth-order (pulse) basis functions and a triangular mesh approximation to *S*, Equation (1) becomes discretized as

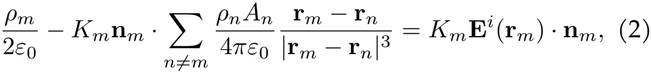

where *A*_*n*_ is the area of the *n*-th triangular facet. The summation in Equation (2) is accelerated with the FMM. A semi-analytic near-field correction is applied [48] and a flexible generalized minimal residual (GMRES) method is performed to obtain an estimate of *ρ*. More details on the general theory and integration of the boundary element method with FMM can be found in [33]. For TES applications, the incident field is set to zero and the full solution is obtained by means of additional boundary conditions [26, 12]. In TES applications requiring a high degree of accuracy, we recommend employing the `accurate` setting described below, which uses a high number of neighbor integrals and achieves under 1% relative error with respect to the semi-analytic solution for TES in the concentric spheres model.

### Data Acquisition

We include a 40-tissue, non-nested human head model, referred to as `#184-S40` (see Data availability). A T1-weighted MRI was acquired on a GE Signa Premier 3 T scanner at 0.69 mm isotropic resolution; no T2 image was used. The head was segmented into 40 tissues with Sim4Life [42], and the resulting surfaces were smoothed with Laplacian smoothing (strength 0.1, 100 iterations), keeping the vertices at the junctions of adjacent tissue surfaces fixed so that the combined mesh preserves the original non-nested junctions. The volunteer provided explicit written informed consent for the acquisition of the data, for the distribution of the model, and for the publication of potentially identifiable MRI-derived images, including complete facial anatomy, as shown in the figures. Approved by the Worcester Polytechnic Institute IRB 240689 (Neva Electromagnetics). The model is available as described in the Data availability section.

### Design philosophy

The BEM-FMM Python package is open source and designed to be easily modifiable, expandable, and scalable. It comprises a GUI and a Python library that enables the user to interactively or programmatically conduct brain stimulation modeling. The package manages its own dependencies and automatically performs necessary updates. The GUI is lightweight and allows execution to be carried out locally or on a separate more powerful machine.

The design of both the GUI and the library ensures compatibility between different hardware and operating systems and has been developed to run on laptops, workstations, and HPC clusters.

### Main features

BEM-FMM Python is available on Windows, macOS, and Linux. The package and GUI provide:

- A full Python module for quasi-static electromagnetic modeling.
- A companion C library with functions for nearfield integral and potential integral calculations, with Python and MATLAB wrappers.
- A GUI for the interactive setup of modeling experiments with TES and TMS. Both nested and non-nested models can be employed, and the conductivities can be specified for each tissue in an interactive tab.
- A set of scripts executable through the command line to perform the GUI operations in batch mode.
- A TMS solver admitting non-nested head models and any number of coils. The package includes 8 default coil designs to choose from and allows the user to include custom-made coils.
- A TES solver admitting non-nested head models, and arbitrarily many independently-driven voltage electrodes of elliptical, rectangular, polygonal, or custom-made electrode shapes.
- Three test models: a concentric spheres model, a 7-tissue FreeSurfer-segmented model from the HCP dataset, and a 40-tissue model `#184-S40`.
- Tools for visualization of volumetric field plots in any slicing plane of the user’s choice, and plots of fields, charges, potentials, and other magnitudes on any one of the mesh surfaces. All output quantities can be exported as `.mat, .npz, .csv`, or `.pkl` files.

### Implementation

The BEM-FMM Python package relies on the FMM3D Library of the Flatiron Institute [1, 6] for all FMM computations. The GUI is built with Qt through PySide6 for windows and controls, with VTK through vedo for the 3D viewers, and with Matplotlib for the plots. The solver uses NumPy and SciPy for arrays, sparse matrices and LU factors, and scikit-learn for nearest neighbor search.

The workflow is organized in project folders that store a head model together with its coil and electrode setup. The GUI automatically caches the more computationally expensive outputs of each project, such as the surface charge solution and the nearfield corrections, to accelerate subsequent calculations over a new session. These outputs are stored on the disk and keyed by a hash of the inputs. Thus, changing the displayed quantities, the slice planes, or exporting files does not repeat past computations.

Three TMS and TES solver preset settings have been provided: `fast, default`, and `accurate`. These settings, shown in Table 1, have been fine-tuned in accordance with the neighbor integral benchmarks of Figure 3. The `fast` preset provides the user with a lightweight calculation intended for exploratory and non-critical applications. The `default` preset provides additional accuracy at the expense of memory and runtime, while still keeping the execution feasible within a mid-tier laptop. The `accurate` preset provides the high accuracy needed for critical applications, but may only be feasible within a mid-to-high tier workstation. Additionally, custom user settings may be specified as desired within the GUI.

**Table 1.** Solver presets. The memory usage (MB per 1000 triangles) and the relative error were measured for TES on the 4-layer concentric spheres model, with the error taken against the semi-analytical solution. Memory usage using realistic models is summarized in Table 2. More details may be found the supplementary material.

|  | Neighbors |  |  |  |
| Preset | E-field | Potential | Memory | Error |
|---|---|---|---|---|
| fast | 16 | 4 | < 5 MB / 1k tris | < 4% |
| default | 32 | 16 | < 6 MB / 1k tris | < 2% |
| accurate | 128 | 64 | < 12 MB / 1k tris | < 1% |

The package is fully documented with a user guide for the GUI and command line, a description of file formats and of the method, and a reference for every module.

The package and GUI are able to process head models of both nested and non-nested type in .stl, .obj, .ply, or .vtk format. The GUI allows the user to perform mesh reordering and merging, and to specify tissue conductivities easily by typing them directly on a panel. A model is internally encoded by a short text file in YAML format (the tissue index) that gives each tissue a conductivity, the tissue outside it, and the location of its mesh file. These YAML files can be edited either directly or using the GUI’s model tab. There is also a feature for the automatic assignment of conductivity values according to preset values from known sources in the literature [15, 16, 17, 36, 3].

For the TMS coils, the GUI can specify two different kinds of wire, uniform (Litz wire) and non-uniform (skin effect) [28], and two different kinds of cross section for the wires, elliptic and rectangular. The BEM-FMM TMS coil designer [43] can be used to export coil designs which are fully compatible with the BEM-FMM Python library and GUI. Coils can be dragged over the head, positioned by coordinates, twisted about their axes, flipped, or aimed at a point picked on any tissue; for instance, a user can target a point on the white matter.

Using TES mode, the user can place electrodes on the skin. There are several preset shapes for the electrodes (elliptical, rectangular, and polygonal) which allow additional customization like scaling, rotation, and rounding of corners. The user can also prescribe a custom-made shape in JSON file format. Each electrode is imprinted on the mesh by subdividing triangles in order to conform to the shape of the electrode. Each electrode prescribes a voltage value: at the end of the BEM-FMM iteration, the solver will converge to a solution in which the potential of each electrode is uniform and equal to its assigned value. Anodes are displayed in red and cathodes in blue; electrodes prescribing a voltage of 0 are displayed in gray.

Critical components of the BEM-FMM Python package have been programmed in C language, ensuring compatibility with the C99 standards, and parallelized with OpenMP. These form a companion repository called BEM-FMM C (cbemfmm) which implements the calculation of potential integrals and **E**-field integrals between triangles according to the analytical formulas of [48] and cubature rules of [8]. These integrals are subsequently used to correct the raw FMM solution among nearby triangles. This repository also provides Python and MATLAB wrappers and it is compiled within the package as a wheel to be deployed. The rest of the solver is in NumPy/SciPy and vectorized where possible. All pre-compiled binaries included have been optimized as much as possible while keeping compatibility across machines.

### Package Workflow

A typical workflow for the use of the GUI is illustrated in Figure 2. The user begins by importing a model from a collection of meshes, typically in .stl format, and by specifying a conductivity value for each tissue. Note that in our examples shown in this manuscript, we use human head models; it is equally possible to select any kind of mesh model, e.g. the 4-layer sphere model. Also note that these models do not need to be nested. The user may then choose between TES and TMS mode. In TES mode the user can place electrodes on the skin, or some other desired imprinting surface, in the `Electrodes` tab. The electrode shape, size, and voltage may be specified. Invalid electrode setups (such as those where no potential difference is specified) are automatically rejected and an error will be raised. In TMS mode, the user may place TMS coils in the `Coils` tab. There are a variety of preset coils to choose from; coils may also be loaded from a file exported by the coil designer [43]. Placement is controlled by clicking and dragging the coil into the desired position. The coil position and orientation may be further fine-tuned, and the current rate of change may be specified, in the parameters panel. The volumetric E-field may be calculated and plotted on specified slice planes defined in the `Planes` tab. Solver settings are selected in the `Solve` tab, and the results may be viewed in the `Results` tab.

**Figure 1.**
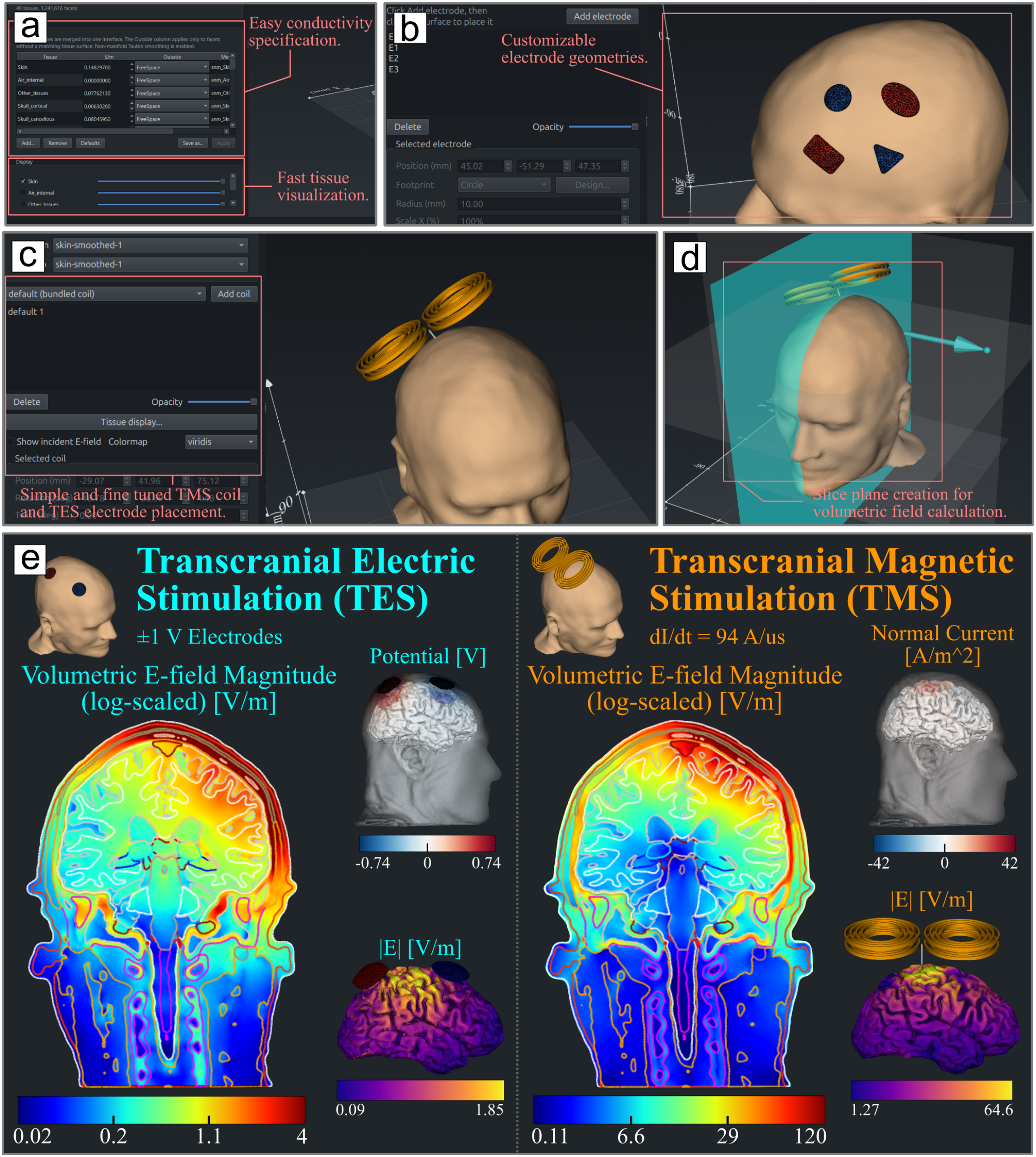
The GUI is designed to streamline the process of TMS/TES modeling. a) The tissue conductivities are easily specified, and the built-in 3D viewer allows for fast model visualization. b) Electrode geometries can be customized to accommodate more realistic setups. c) TMS coil and TES electrode placement is simple and intuitive, where stimulators can be clicked-and-dragged freely on the model. Stimulator placement can be precisely controlled in the parameter panel. d) Slice plane creation and visualization is used for computing volumetric fields. e) Selected results of transcranial electric stimulation (TES, left) and transcranial magnetic stimulation (TMS, right) modeling using BEM-FMM Python. The solver was run using the `accurate` preset on a Windows laptop workstation (Intel(R) Core(TM) Ultra 7 265HX (2.60 GHz), 32.0 GB RAM), and converged with a GMRES residual below 10^*−*5^ in approximately 2 minutes.

**Figure 2.**
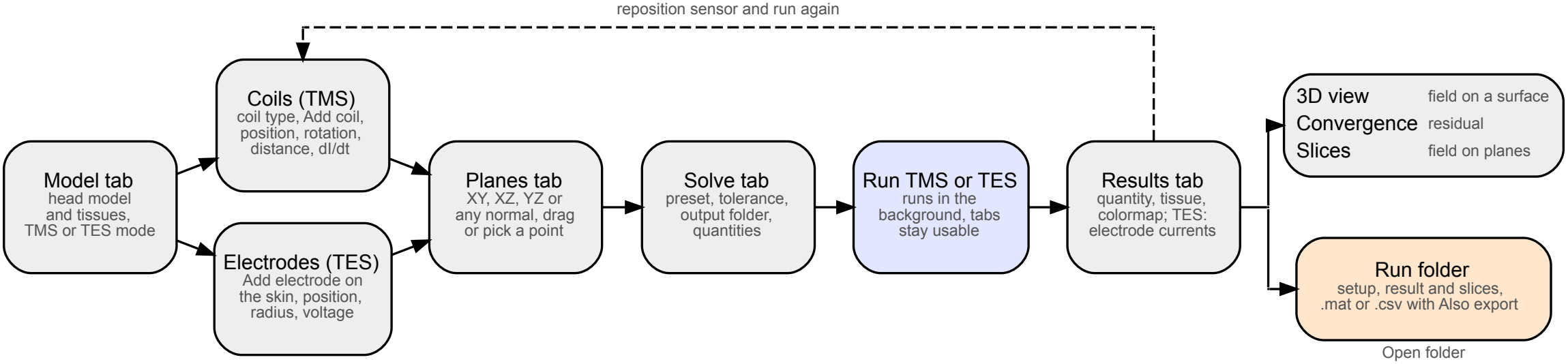
A step-by-step diagram of a workflow using the BEM-FMM Python GUI. After the head model is loaded, and the conductivity values are assigned, the user can select either TMS or TES mode. Slicing planes can be selected for generating volumetric field figures. After the BEM-FMM iteration is completed, the user can visualize and export the output. Fully guided video tutorials are available in the supplements.

**Figure 3.**
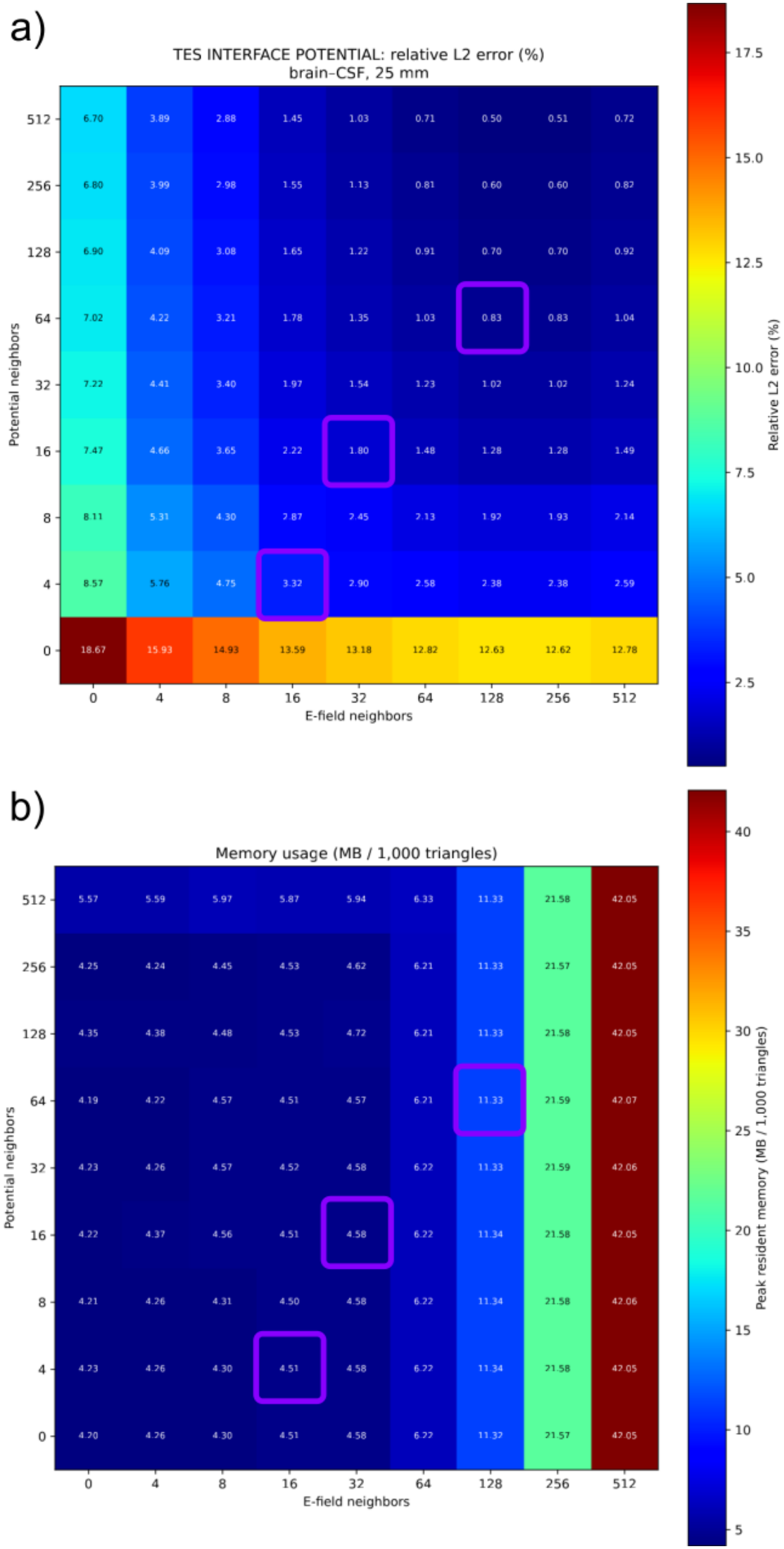
a) Relative error for the solution (potential) of the BEM-FMM Python TES numerical solution to the semianalytical solution for TES in a concentric spheres model with 4 layers on the brain-csf interface. Each coordinate corresponds to a different configuration of potential and **E**-field neighbor integrals; b) memory usage (MB per 1000 triangles) for the same experiment. Since the potential integrals are only computed between the imprinted electrodes and the rest of the model triangles, their contribution to the total memory usage is linear as opposed to quadratic for the **E**-field correction. In both a) and b) highlighted squares in violet correspond to the three presets of the software.

### Benchmarking

We benchmarked the BEM-FMM Python package for both performance and accuracy, using the three solver presets, on the following hardware and operating systems.

- `TUX`: a computing node of the WPI Turing cluster with 32 AMD EPYC 9654 CPU cores and 256 GB of RAM requested, operating on Ubuntu 24.04.
- `ARC-11`: a workstation with two Intel Xeon Platinum 8462Y+ processors (Sapphire Rapids) with 64 cores and 128 logical processors in total and 1 TB of RAM, operating on Microsoft Windows Server 2022.
- `JOULES`: a workstation with two Intel Xeon Gold 6542Y processors (Emerald Rapids) with 48 cores in total and 512 GB of RAM, operating on Microsoft Windows Server 2025.
- `ECE-93`: a Dell Precision 5860 Tower with an Intel(R) Xeon(R) w5-2445, 2096MHz processor with 10 cores and 20 logical processors, with 128 GB of installed RAM, operating on Microsoft Windows 11 Enterprise.
- `MAC`: an Apple M1 with 8 cores and 16 GB of RAM, operating on macOS 26.7.

For each preset, every machine ran three simulations of TMS and TES on the 11041 Human Connectome Project (HCP) model [45] with a 7-tissue segmentation (skin, bone, CSF, GM, cerebellum, WM and ventricles) generated using the `headreco/charm` pipeline of SimNIBS [39], first on its original mesh (873,578 triangles), then with one and two levels of uniform refinement (3,494,312 and 13,977,248 triangles, respectively) as memory allowed. TES benchmarking results can be found in Table 2 and Figure 4. Additional benchmarking results may be found in the supplementary materials.

**Figure 4.**
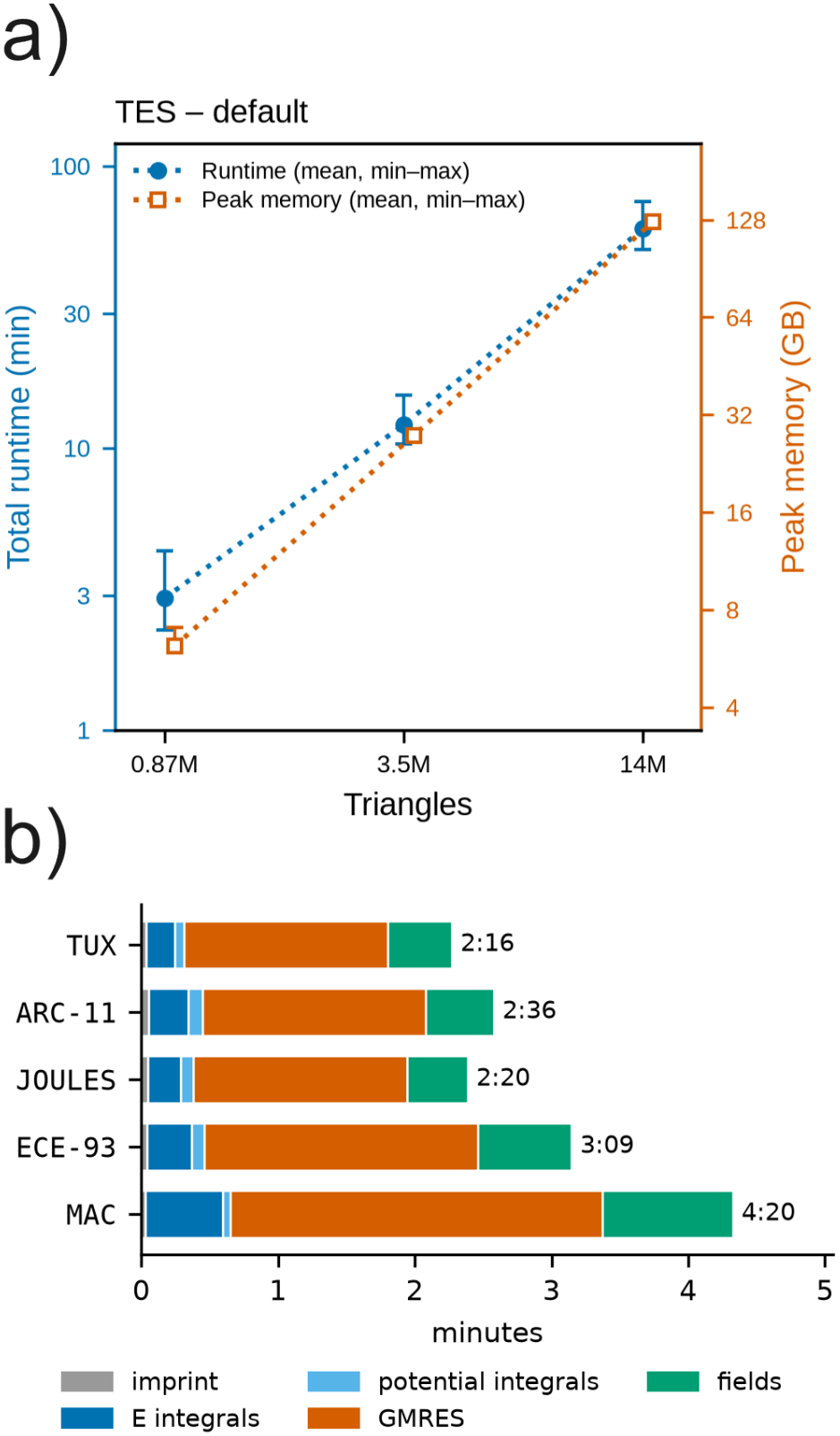
a) Total runtime and peak memory usage of TES in the `default` setting on 3 levels of refinement (original mesh, 1:4, and 1:16 subdivision). Each point displayed is the average across machines and the maximum and minimum are shown in the bars; b) runtime breakdown across different stages of the workflow.

**Table 2.** Runtime and peak memory usage statistics for TES in all preset settings aggregated over all machines using the 11041 HCP head model (874,046 triangles).

|  | Preset | mean | median | sd | min | max |
|---|---|---|---|---|---|---|
| Runtime | fast | 3:11 | 2:26 | 1:13 | 2:09 | 4:48 |
|  | default | 2:56 | 2:36 | 0:51 | 2:16 | 4:20 |
|  | accurate | 4:17 | 3:10 | 1:40 | 2:58 | 6:10 |
| Memory | fast | 5.9 | 5.7 | 0.5 | 5.6 | 6.7 |
|  | default | 6.2 | 6.0 | 0.5 | 5.9 | 7.1 |
|  | accurate | 8.3 | 8.3 | 0.2 | 8.0 | 8.4 |

## Conclusion

So far, BEM-FMM implementations have been limited to MATLAB releases and thus were not accessible to those users who lacked the necessary licenses. The new BEM-FMM Python brings a free and open-source alternative to conventional BEM and FEM to clinicians, neuroscientists, and developers, which can be used as a toolkit for non-invasive neuromodulation, or as a library to perform modeling experiments in quasi-static electromagnetics. The package has been thoroughly tested in different platforms to ensure accuracy and reproducibility of the results, and has been developed in a modular manner that enables users to modify and extend the package. It is our hope that with this package, researchers will have the ability to perform accurate simulations with increasingly complex models that may have been previously out of their reach. Our team is actively maintaining and developing the package to include further features and improve performance in future releases.

## Supporting information

Supplementals: Tables, Figures, Theory and Videos

## Data availability

- The latest version of the BEM-FMM Python package can be found in https://github.com/BEM-FMM-Team/bem-fmm-python/
- The latest version of the BEM-FMM C package can be found in https://github.com/BEM-FMM-Team/cbemfmm
- The 40-tissue head model `#184-S40` is distributed with the written informed consent of the volunteer at https://github.com/BEM-FMM-Team/models under the CC BY 4.0 license.
- The supplementary material includes video tutorials explaining the use and main features of the BEM-FMM Python GUI.

## Acknowledgments

A.N. was supported by the NIBIB Grant P41EB030006 and the Chernowitz Medical Research Foundation. All other authors were supported by the NIBIB Grant 1R01EB035484, and the NIMH Grant 1R01MH130490.

## Author contributions

**S.P**.: Methodology, Software, Validation, Visualization, Writing — original draft, Writing — review & editing; **D.A.D**.: Conceptualization, Formal analysis, Investigation, Methodology, Project administration, Software, Supervision, Validation, Visualization, Writing — original draft, Writing — review & editing; **W.A.W**.: Methodology, Software, Writing — review & editing; **D.T**.: Data curation, Resources, Writing — review & editing; **A.N**.: Validation, Writing — review & editing; **G.M.N**.: Data curation, Resources, Writing — review & editing; **S.N.M**.: Conceptualization, Funding acquisition, Methodology, Project administration, Software, Supervision, Writing – review & editing; **G.N.P**.: Conceptualization, Formal analysis, Investigation, Methodology, Project administration, Software, Supervision, Validation, Visualization, Writing — original draft, Writing — review & editing.

