## Supplementals: Tables, Figures, Theory and Videos for "BEM-FMM Python: A portable open source software library and toolkit for quasi-static bioelectromagnetic modeling and neuromodulation": bemfmm_python_supp.pdf

### BEM-FMM Python: A portable open source software library and toolkit for quasi-static bioelectromagnetic modeling and neuromodulation Supplementary materials: Tables, Figures, and Validation.


Shawn Pande[1*], Derek A. Drumm[1], William A. Wartman[1], Dexuan Tang[1], Gregory M. Noetscher[1], Aapo Nummenmaa[2], Sergey N. Makaroff[1,2], and Guillermo Núñez Ponasso[1]

[1]Dept. of Electrical & Computer Engineering, Worcester Polytechnic Institute, Worcester, MA, USA
[2]Athinoula A. Martinos Center for Biomedical Imaging, Department of Radiology, Massachusetts General Hospital, Boston, MA, USA
[*]corresponding author spande@wpi.edu


Friday 18th December, 2026

In this document, we include additional tables of runtime and memory usage statistics, as well as additional figures and more details on the validation of the TES solver against the semi-analytic TES solution for the concentric spheres model. Video tutorials are included in a separate supplement.

#### Tables

Table S1: Median runtime (hr:min:sec) of the calculations of the near field integral ($\mathbf{E}$), potential integral ($\phi$), and total solver time, and peak memory (GB) of every preset on the 7 tissue 11041 model, on its original mesh and 2 additional refinement levels. TES meshes have a few more triangles because the electrodes are imprinted. Blanks are cases that a machine could not run due to memory constraints. Additional benchmarking tables can be found in the supplementary material.

| | | | `TUX` | | | | `ARC-11` | | | | `JOULES` | | | | `ECE-93` | | | | `MAC` | | | |
|---|---|---|---|---|---|---|---|---|---|---|---|---|---|---|---|---|---|---|---|---|---|---|
| Mode | Preset | Triangles | $\mathbf{E}$ | $\phi$ | total | GB | $\mathbf{E}$ | $\phi$ | total | GB | $\mathbf{E}$ | $\phi$ | total | GB | $\mathbf{E}$ | $\phi$ | total | GB | $\mathbf{E}$ | $\phi$ | total | GB |
| TMS | `fast` | 873,578 | 0:05 | – | 1:52 | 4.2 | 0:06 | – | 2:01 | 4.3 | 0:07 | – | 1:43 | 4.3 | 0:07 | – | 2:34 | 4.2 | 0:04 | – | 3:29 | 6.3 |
| | `default` | | 0:08 | – | 1:50 | 4.4 | 0:12 | – | 1:53 | 4.4 | 0:10 | – | 1:46 | 4.4 | 0:11 | – | 2:40 | 4.4 | 0:07 | – | 3:35 | 6.8 |
| | `accurate` | | 0:26 | – | 2:13 | 8.7 | 0:38 | – | 2:22 | 8.6 | 0:34 | – | 2:12 | 8.6 | 0:35 | – | 3:08 | 8.6 | 0:28 | – | 3:59 | 7.9 |
| | `fast` | 3,494,312 | 0:22 | – | 8:46 | 17.2 | 0:35 | – | 9:18 | 17.2 | 0:26 | – | 7:47 | 17.2 | 0:26 | – | 12:01 | 17.2 | | | | |
| | `default` | | 0:33 | – | 9:00 | 17.8 | 0:57 | – | 9:51 | 17.9 | 0:43 | – | 8:39 | 17.8 | 1:25 | – | 17:36 | 17.8 | | | | |
| | `accurate` | | 1:45 | – | 10:30 | 33.9 | 2:59 | – | 12:18 | 33.9 | 2:14 | – | 10:31 | 33.9 | 4:50 | – | 21:52 | 33.9 | | | | |
| | `fast` | 13,977,248 | 1:51 | – | 49:45 | 81.7 | 2:26 | – | 36:34 | 81.7 | 2:00 | – | 35:27 | 81.7 | 2:15 | – | 1:02:12 | 81.7 | | | | |
| | `default` | | 2:44 | – | 49:04 | 84.2 | 4:24 | – | 43:46 | 84.2 | 2:59 | – | 35:25 | 84.2 | 3:23 | – | 56:02 | 84.2 | | | | |
| | `accurate` | | 7:58 | – | 54:12 | 148.6 | 11:52 | – | 48:46 | 155.2 | 11:03 | – | 47:18 | 155.2 | | | | | | | | |
| TES | `fast` | 874,046 | 0:07 | 0:02 | 2:09 | 5.6 | 0:10 | 0:04 | 2:26 | 5.7 | 0:08 | 0:03 | 2:23 | 5.7 | 0:17 | 0:06 | 4:48 | 5.6 | 0:19 | 0:02 | 4:13 | 6.7 |
| | `default` | | 0:13 | 0:04 | 2:16 | 5.9 | 0:17 | 0:06 | 2:36 | 6.0 | 0:15 | 0:05 | 2:20 | 6.0 | 0:20 | 0:05 | 3:09 | 5.9 | 0:34 | 0:03 | 4:20 | 7.1 |
| | `accurate` | | 0:45 | 0:10 | 2:58 | 8.4 | 0:52 | 0:15 | 3:10 | 8.3 | 0:51 | 0:13 | 3:03 | 8.4 | 1:39 | 0:24 | 6:10 | 8.3 | 2:06 | 0:09 | 6:03 | 8.0 |
| | `fast` | 3,495,196 | 0:31 | 0:11 | 10:54 | 26.5 | 0:40 | 0:18 | 10:08 | 26.4 | 0:34 | 0:13 | 9:58 | 26.4 | 0:47 | 0:14 | 14:36 | 26.4 | | | | |
| | `default` | | 0:52 | 0:18 | 11:44 | 27.7 | 1:04 | 0:26 | 10:53 | 27.7 | 0:57 | 0:21 | 10:21 | 27.7 | 1:23 | 0:22 | 15:25 | 27.6 | | | | |
| | `accurate` | | 3:01 | 0:42 | 14:24 | 35.2 | 3:38 | 1:00 | 14:41 | 35.1 | 3:08 | 0:49 | 12:45 | 35.1 | 4:47 | 0:54 | 19:42 | 35.1 | | | | |
| | `fast` | 13,979,166 | 2:52 | 6:56 | 1:05:24 | 122.4 | 3:07 | 1:26 | 48:22 | 122.1 | 2:23 | 1:00 | 41:23 | 122.1 | | | | | | | | |
| | `default` | | 5:22 | 6:35 | 1:14:51 | 127.4 | 4:30 | 1:57 | 50:35 | 127.1 | 3:51 | 1:33 | 54:20 | 124.9 | | | | | | | | |
| | `accurate` | | 16:29 | 8:22 | 1:22:04 | 157.5 | 14:46 | 4:15 | 1:05:41 | 157.1 | 12:46 | 3:23 | 57:22 | 157.1 | | | | | | | | |

Table S2: Median runtime (hr:min:sec) of the calculations of every TMS solver step, and peak memory (GB) of every preset on the 7 tissue 11041 model, on its original mesh and 2 additional refinement levels. Total time leaves out loading and refining the mesh. GB is peak memory used. sd is the standard deviation of the total over the 3 runs

| Triangles | Preset | Machine | **E** integrals | incident field | GMRES | fields | total | sd | GMRES % | iterations | GB |
|---|---|---|---|---|---|---|---|---|---|---|---|
| 873,578 | `fast` | `TUX` | 0:05 | 0:00 | 1:11 | 0:35 | 1:52 | 0:04 | 63 | 48 | 4.2 |
| | | `ARC-11` | 0:06 | 0:01 | 1:18 | 0:36 | 2:01 | 0:07 | 65 | 48 | 4.3 |
| | | `JOULES` | 0:07 | 0:01 | 1:08 | 0:28 | 1:43 | 0:13 | 66 | 48 | 4.3 |
| | | `ECE-93` | 0:07 | 0:01 | 1:33 | 0:54 | 2:34 | 0:00 | 60 | 48 | 4.2 |
| | | `MAC` | 0:04 | 0:00 | 1:59 | 1:25 | 3:29 | 0:00 | 57 | 48 | 6.3 |
| | `default` | `TUX` | 0:08 | 0:00 | 1:09 | 0:32 | 1:50 | 0:03 | 63 | 49 | 4.4 |
| | | `ARC-11` | 0:12 | 0:01 | 1:11 | 0:30 | 1:53 | 0:08 | 63 | 49 | 4.4 |
| | | `JOULES` | 0:10 | 0:01 | 1:08 | 0:28 | 1:46 | 0:02 | 64 | 49 | 4.4 |
| | | `ECE-93` | 0:11 | 0:01 | 1:36 | 0:54 | 2:40 | 0:01 | 60 | 49 | 4.4 |
| | | `MAC` | 0:07 | 0:00 | 2:02 | 1:25 | 3:35 | 0:01 | 57 | 49 | 6.8 |
| | `accurate` | `TUX` | 0:26 | 0:01 | 1:13 | 0:32 | 2:13 | 0:03 | 55 | 48 | 8.7 |
| | | `ARC-11` | 0:38 | 0:01 | 1:14 | 0:31 | 2:22 | 0:10 | 52 | 48 | 8.6 |
| | | `JOULES` | 0:34 | 0:01 | 1:10 | 0:28 | 2:12 | 0:02 | 53 | 48 | 8.6 |
| | | `ECE-93` | 0:35 | 0:01 | 1:38 | 0:54 | 3:08 | 0:00 | 52 | 48 | 8.6 |
| | | `MAC` | 0:28 | 0:00 | 2:06 | 1:25 | 3:59 | 0:01 | 53 | 48 | 7.9 |
| 3,494,312 | `fast` | `TUX` | 0:22 | 0:02 | 6:01 | 2:21 | 8:46 | 0:08 | 69 | 50 | 17.2 |
| | | `ARC-11` | 0:35 | 0:01 | 6:17 | 2:26 | 9:18 | 0:26 | 68 | 50 | 17.2 |
| | | `JOULES` | 0:26 | 0:01 | 5:18 | 1:59 | 7:47 | 0:24 | 68 | 50 | 17.2 |
| | | `ECE-93` | 0:26 | 0:01 | 7:33 | 4:00 | 12:01 | 2:41 | 63 | 50 | 17.2 |
| | | `MAC` | *skipped, exceeds available RAM* | | | | | | | | |
| | `default` | `TUX` | 0:33 | 0:02 | 6:06 | 2:21 | 9:00 | 0:09 | 68 | 50 | 17.8 |
| | | `ARC-11` | 0:57 | 0:01 | 6:26 | 2:27 | 9:51 | 0:06 | 65 | 50 | 17.9 |
| | | `JOULES` | 0:43 | 0:01 | 5:54 | 2:03 | 8:39 | 0:24 | 68 | 50 | 17.8 |
| | | `ECE-93` | 1:25 | 0:03 | 11:08 | 4:53 | 17:36 | 0:23 | 63 | 50 | 17.8 |
| | | `MAC` | *skipped, exceeds available RAM* | | | | | | | | |
| | `accurate` | `TUX` | 1:45 | 0:02 | 6:20 | 2:22 | 10:30 | 0:11 | 60 | 49 | 33.9 |
| | | `ARC-11` | 2:59 | 0:02 | 6:55 | 2:27 | 12:18 | 0:02 | 56 | 49 | 33.9 |
| | | `JOULES` | 2:14 | 0:01 | 6:28 | 1:48 | 10:31 | 0:53 | 62 | 49 | 33.9 |
| | | `ECE-93` | 4:50 | 0:03 | 12:15 | 4:57 | 21:52 | 0:28 | 56 | 49 | 33.9 |
| | | `MAC` | *skipped, exceeds available RAM* | | | | | | | | |
| 13,977,248 | `fast` | `TUX` | 1:51 | 0:07 | 37:29 | 10:03 | 49:45 | 2:26 | 75 | 51 | 81.7 |
| | | `ARC-11` | 2:26 | 0:05 | 26:21 | 7:44 | 36:34 | 0:20 | 72 | 51 | 81.7 |
| | | `JOULES` | 2:00 | 0:04 | 26:01 | 6:58 | 35:27 | 6:52 | 73 | 51 | 81.7 |
| | | `ECE-93` | 2:15 | 0:05 | 43:21 | 16:29 | 1:02:12 | 7:43 | 70 | 51 | 81.7 |
| | `default` | `TUX` | 2:44 | 0:07 | 37:11 | 9:03 | 49:04 | 2:49 | 76 | 51 | 84.2 |
| | | `ARC-11` | 4:24 | 0:07 | 30:52 | 8:44 | 43:46 | 0:19 | 71 | 51 | 84.2 |
| | | `JOULES` | 2:59 | 0:04 | 25:26 | 7:01 | 35:25 | 6:55 | 72 | 51 | 84.2 |
| | | `ECE-93` | 3:23 | 0:06 | 38:49 | 13:47 | 56:02 | 0:22 | 69 | 51 | 84.2 |
| | `accurate` | `TUX` | 7:58 | 0:07 | 37:04 | 9:05 | 54:12 | 0:10 | 68 | 51 | 148.6 |
| | | `ARC-11` | 11:52 | 0:06 | 29:15 | 7:44 | 48:46 | 4:29 | 60 | 51 | 155.2 |
| | | `JOULES` | 11:03 | 0:05 | 28:59 | 7:11 | 47:18 | 4:15 | 61 | 51 | 155.2 |
| | | `ECE-93` | *skipped, exceeds available RAM* | | | | | | | | |

Table S3: Median runtime (hr:min:sec) of the calculations of every TES solver step, and peak memory (GB) of every preset on the 7 tissue 11041 model, on its original mesh and 2 additional refinement levels. Total time leaves out loading and refining the mesh. GB is peak memory used. sd is the standard deviation of the total over the 3 runs

| Triangles | Preset | Machine | imprint | $\mathbf{E}$ integrals | $\phi$ integrals | GMRES | fields | total | sd | GMRES % | iterations | GB |
|---|---|---|---|---|---|---|---|---|---|---|---|---|
| 874,046 | fast | TUX | 0:02 | 0:07 | 0:02 | 1:28 | 0:28 | 2:09 | 0:02 | 68 | 51 | 5.6 |
| | | ARC-11 | 0:04 | 0:10 | 0:04 | 1:33 | 0:33 | 2:26 | 0:10 | 64 | 51 | 5.7 |
| | | JOULES | 0:03 | 0:08 | 0:03 | 1:35 | 0:27 | 2:23 | 0:15 | 67 | 51 | 5.7 |
| | | ECE-93 | 0:05 | 0:17 | 0:06 | 3:19 | 1:01 | 4:48 | 0:14 | 69 | 51 | 5.6 |
| | | MAC | 0:02 | 0:19 | 0:02 | 2:50 | 1:00 | 4:13 | 0:00 | 67 | 51 | 6.7 |
| | default | TUX | 0:02 | 0:13 | 0:04 | 1:29 | 0:28 | 2:16 | 0:02 | 66 | 51 | 5.9 |
| | | ARC-11 | 0:03 | 0:17 | 0:06 | 1:38 | 0:30 | 2:36 | 0:09 | 63 | 51 | 6.0 |
| | | JOULES | 0:03 | 0:15 | 0:05 | 1:34 | 0:27 | 2:20 | 0:14 | 67 | 51 | 6.0 |
| | | ECE-93 | 0:02 | 0:20 | 0:05 | 2:00 | 0:41 | 3:09 | 0:06 | 64 | 51 | 5.9 |
| | | MAC | 0:02 | 0:34 | 0:03 | 2:43 | 0:57 | 4:20 | 0:00 | 63 | 51 | 7.1 |
| | accurate | TUX | 0:02 | 0:45 | 0:10 | 1:32 | 0:28 | 2:58 | 0:03 | 52 | 51 | 8.4 |
| | | ARC-11 | 0:03 | 0:52 | 0:15 | 1:33 | 0:29 | 3:10 | 0:13 | 49 | 51 | 8.3 |
| | | JOULES | 0:03 | 0:51 | 0:13 | 1:30 | 0:27 | 3:03 | 0:04 | 49 | 51 | 8.4 |
| | | ECE-93 | 0:04 | 1:39 | 0:24 | 3:09 | 0:58 | 6:10 | 0:08 | 51 | 51 | 8.3 |
| | | MAC | 0:02 | 2:06 | 0:09 | 2:49 | 0:59 | 6:03 | 0:10 | 47 | 51 | 8.0 |
| 3,495,196 | fast | TUX | 0:10 | 0:31 | 0:11 | 7:47 | 2:15 | 10:54 | 0:16 | 71 | 52 | 26.5 |
| | | ARC-11 | 0:14 | 0:40 | 0:18 | 6:50 | 2:05 | 10:08 | 0:13 | 67 | 52 | 26.4 |
| | | JOULES | 0:12 | 0:34 | 0:13 | 7:03 | 1:46 | 9:58 | 0:07 | 71 | 52 | 26.4 |
| | | ECE-93 | 0:12 | 0:47 | 0:14 | 10:18 | 3:06 | 14:36 | 0:02 | 71 | 52 | 26.4 |
| | | MAC | *skipped, exceeds available RAM* | | | | | | | | | |
| | default | TUX | 0:10 | 0:52 | 0:18 | 8:10 | 2:15 | 11:44 | 0:22 | 70 | 52 | 27.7 |
| | | ARC-11 | 0:15 | 1:04 | 0:26 | 7:02 | 2:07 | 10:53 | 0:50 | 65 | 52 | 27.7 |
| | | JOULES | 0:12 | 0:57 | 0:21 | 6:51 | 1:59 | 10:21 | 0:15 | 66 | 52 | 27.7 |
| | | ECE-93 | 0:12 | 1:23 | 0:22 | 10:19 | 3:06 | 15:25 | 0:37 | 67 | 52 | 27.6 |
| | | MAC | *skipped, exceeds available RAM* | | | | | | | | | |
| | accurate | TUX | 0:10 | 3:01 | 0:42 | 8:07 | 2:21 | 14:24 | 0:10 | 56 | 52 | 35.2 |
| | | ARC-11 | 0:13 | 3:38 | 1:00 | 7:39 | 2:10 | 14:41 | 1:13 | 52 | 52 | 35.1 |
| | | JOULES | 0:12 | 3:08 | 0:49 | 6:34 | 2:00 | 12:45 | 0:44 | 51 | 52 | 35.1 |
| | | ECE-93 | 0:11 | 4:47 | 0:54 | 10:43 | 3:07 | 19:42 | 0:30 | 54 | 52 | 35.1 |
| | | MAC | *skipped, exceeds available RAM* | | | | | | | | | |
| 13,979,166 | fast | TUX | 0:44 | 2:52 | 6:56 | 43:26 | 11:47 | 1:05:24 | 0:50 | 66 | 52 | 122.4 |
| | | ARC-11 | 1:03 | 3:07 | 1:26 | 33:10 | 9:42 | 48:22 | 0:28 | 69 | 52 | 122.1 |
| | | JOULES | 0:53 | 2:23 | 1:00 | 28:48 | 8:17 | 41:23 | 0:17 | 70 | 52 | 122.1 |
| | | ECE-93 | *skipped, exceeds available RAM* | | | | | | | | | |
| | default | TUX | 0:46 | 5:22 | 6:35 | 49:30 | 12:39 | 1:14:51 | 3:05 | 66 | 53 | 127.4 |
| | | ARC-11 | 1:04 | 4:30 | 1:57 | 33:50 | 9:22 | 50:35 | 5:40 | 67 | 53 | 127.1 |
| | | JOULES | 0:52 | 3:51 | 1:33 | 36:47 | 8:47 | 54:20 | 4:48 | 68 | 53 | 124.9 |
| | | ECE-93 | *skipped, exceeds available RAM* | | | | | | | | | |
| | accurate | TUX | 0:46 | 16:29 | 8:22 | 44:46 | 11:42 | 1:22:04 | 3:46 | 55 | 52 | 157.5 |
| | | ARC-11 | 1:02 | 14:46 | 4:15 | 35:56 | 9:44 | 1:05:41 | 6:02 | 55 | 52 | 157.1 |
| | | JOULES | 0:52 | 12:46 | 3:23 | 31:43 | 8:21 | 57:22 | 1:48 | 55 | 52 | 157.1 |
| | | ECE-93 | *skipped, exceeds available RAM* | | | | | | | | | |

### Figures

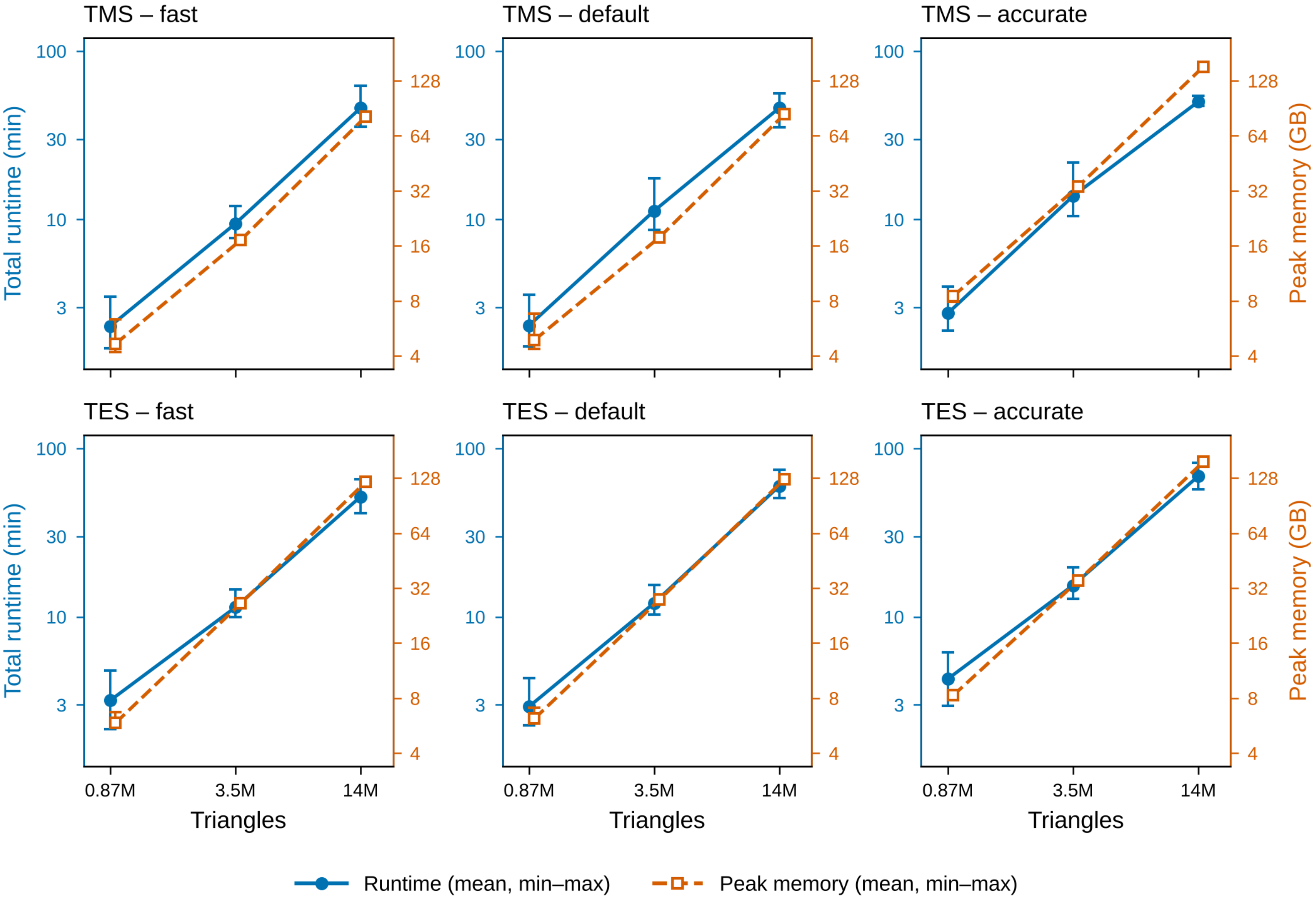


Figure S1: Average runtime and memory usage of all benchmark results across solver presets for TMS and TES.

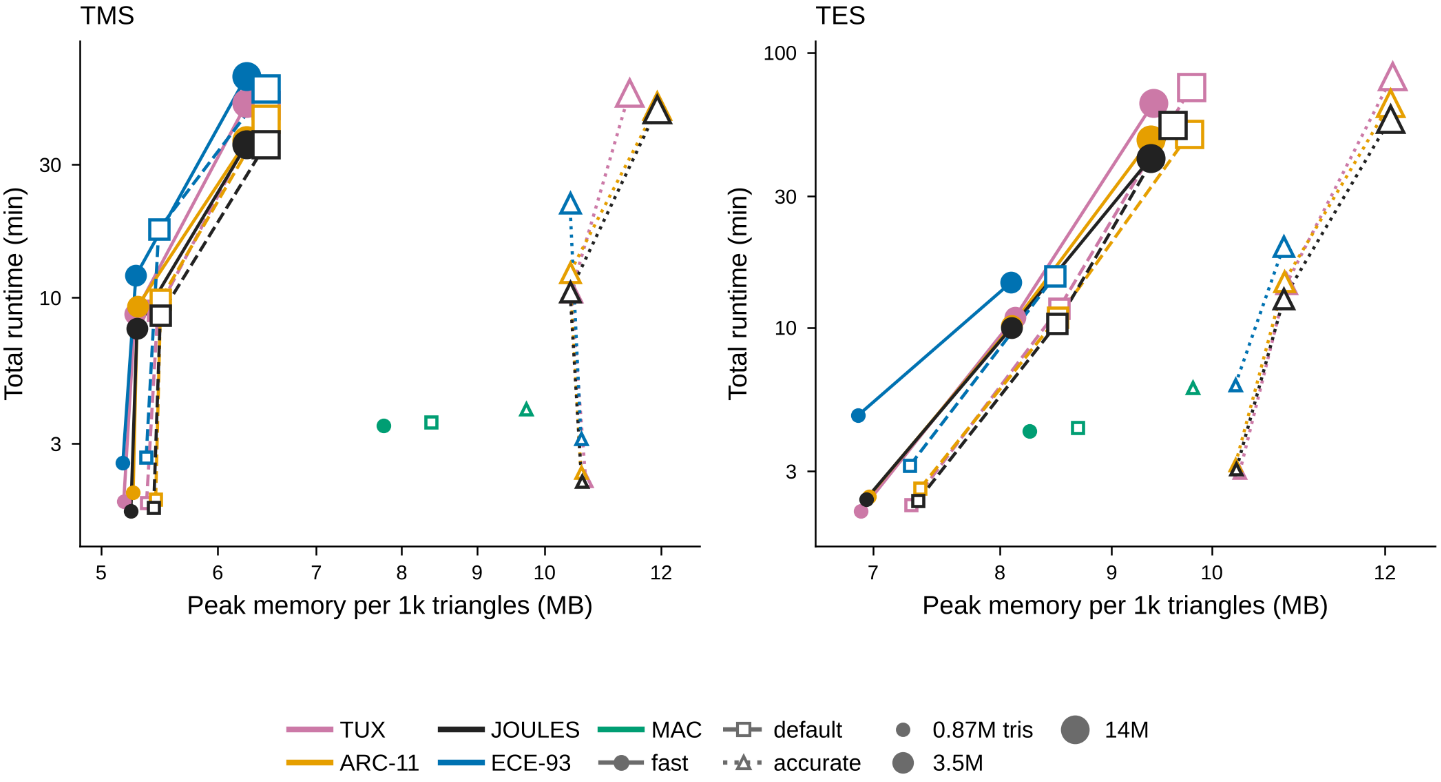


Figure S2: Peak memory vs runtime for all benchmarking results for TMS and TES.

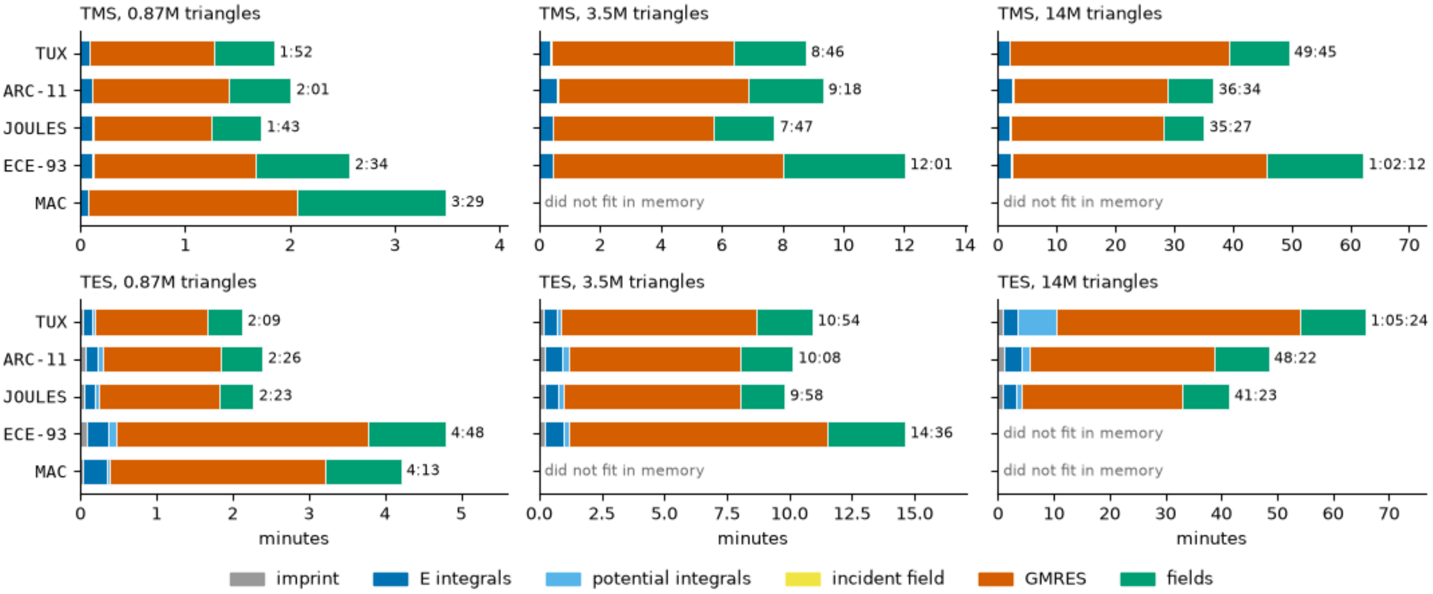


Figure S3: Solver steps of the `fast` preset on every machine, median of 3 runs, with the total at the end of each bar.

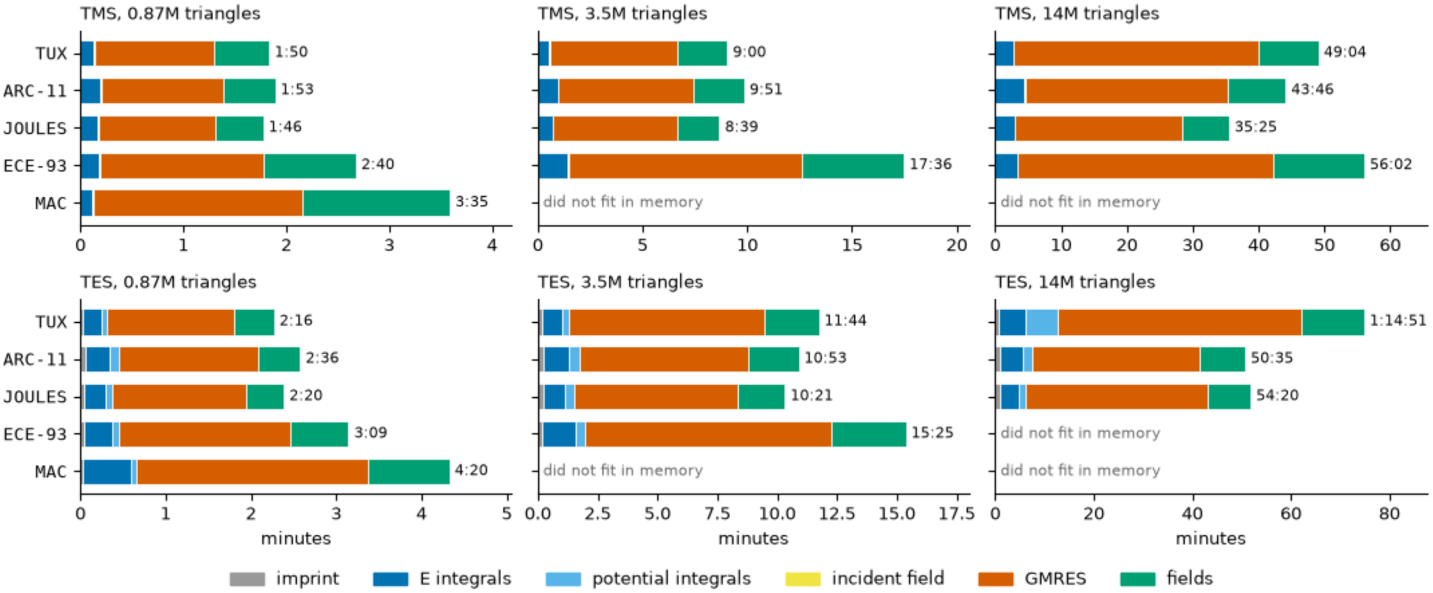


Figure S4: Solver steps of the `default` preset on every machine, median of 3 runs, with the total at the end of each bar.

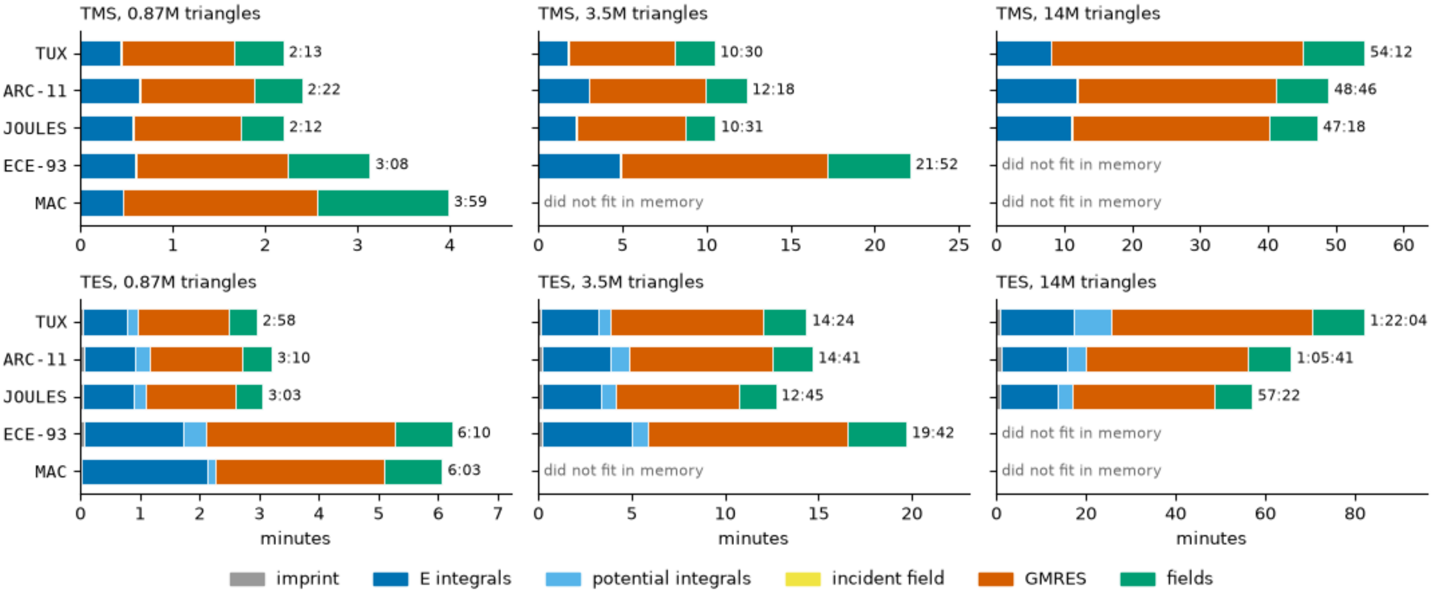


Figure S5: Solver steps of the `accurate` preset on every machine, median of 3 runs, with the total at the end of each bar.

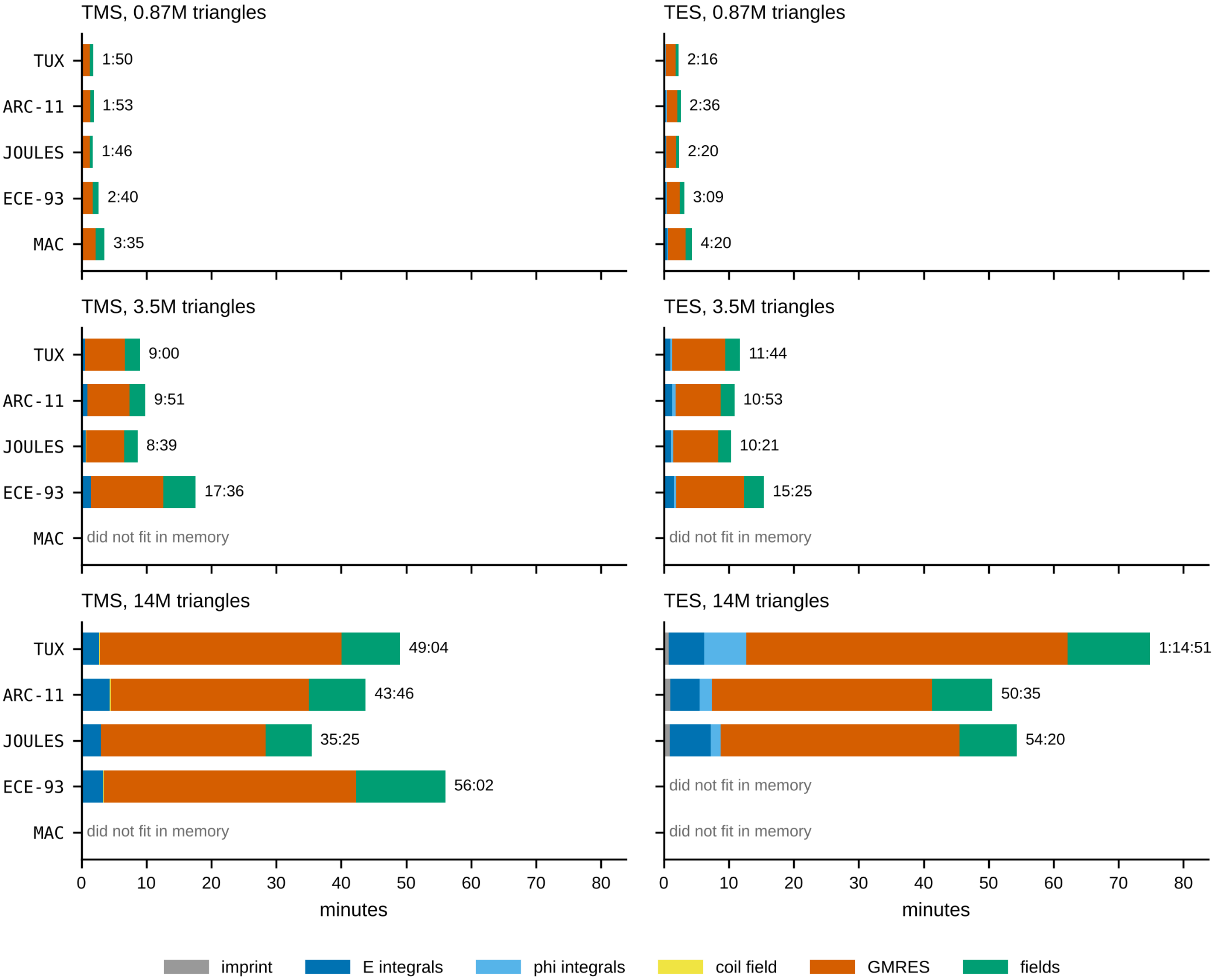


Figure S6: Solver steps of the `default` preset on every machine, plotted on the same time scale.

### TES sphere: reciprocity validation

Two opposite 8 mm electrodes; prescribed voltages +1 V and −1 V.
Brain samples: 1280 locations, equal weight.
Baseline: 128 field and 128 potential neighbors.

Relative L2 vector-field error: 0.396%
Vector RMSE: 0.0058243 V/m
Reference vector RMS: 1.4715 V/m
Current imbalance: 0.000% of absolute electrode current.
Non-electrode outward-flux magnitude: 0.000% of absolute electrode current.

Reference uses the numerical current on each electrode facet, so it is conditional and does not independently validate the electrode currents.
Projected spherical quadrature and the flat mesh also contribute error.
The preset's CSF and bone conductivities are 0.01 and 1.79 S/m.

### TES model: actual imprinted scalp mesh

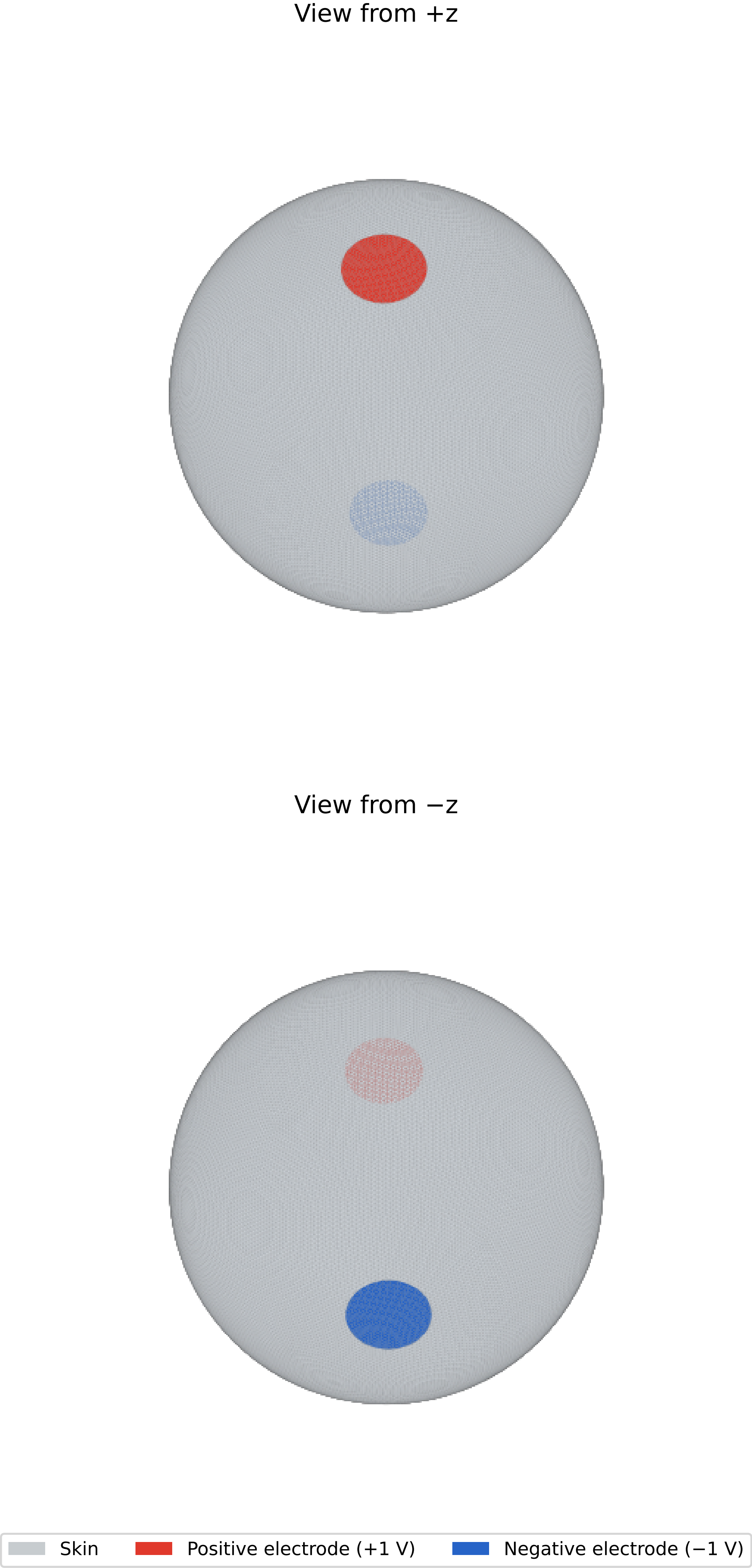

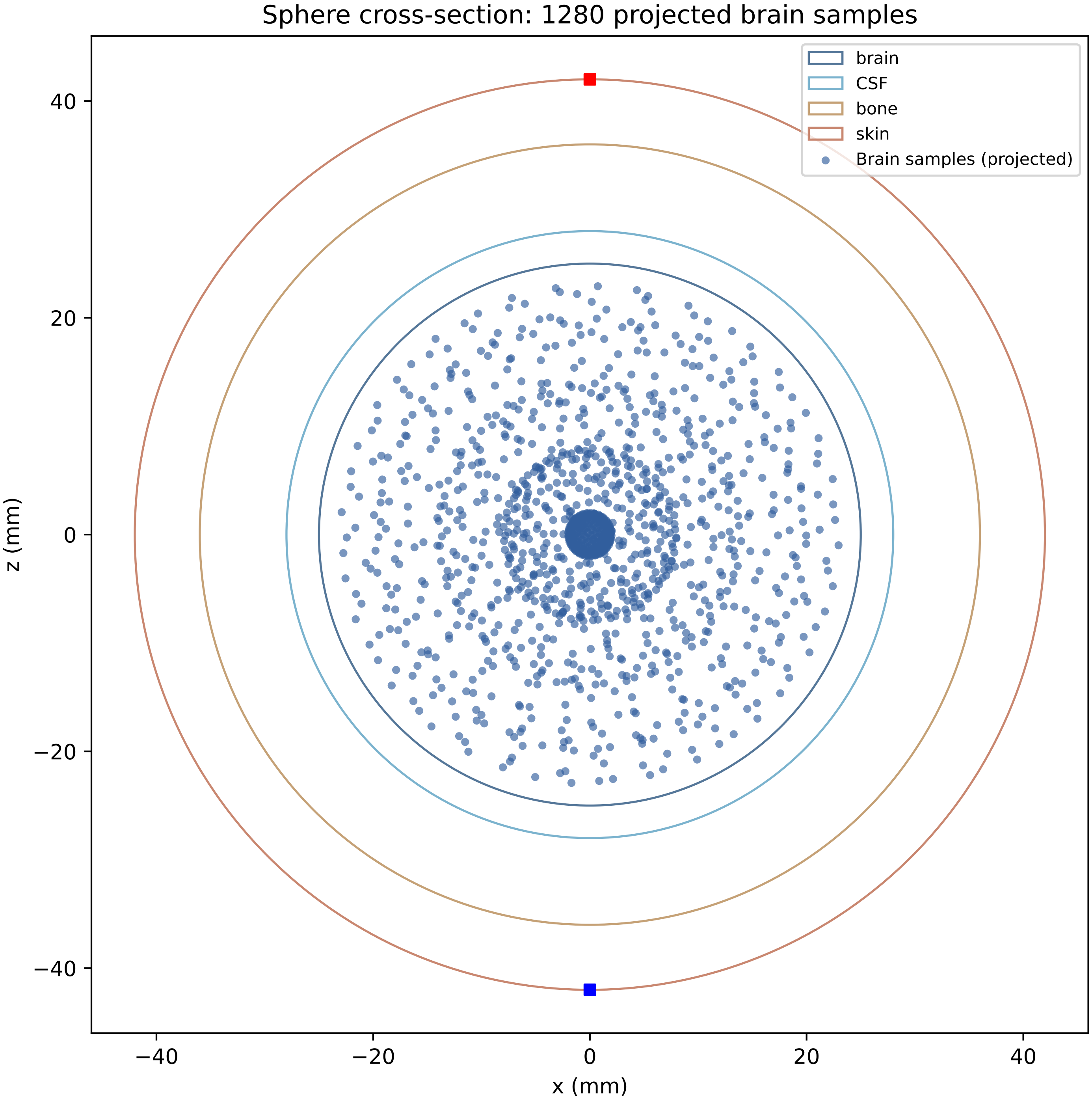

Sphere cross-section: 1280 projected brain samples
brain
CSF
bone
skin
Brain samples (projected)
z (mm)
40
20
0
−20
−40
−40
−20
0
20
40
x (mm)

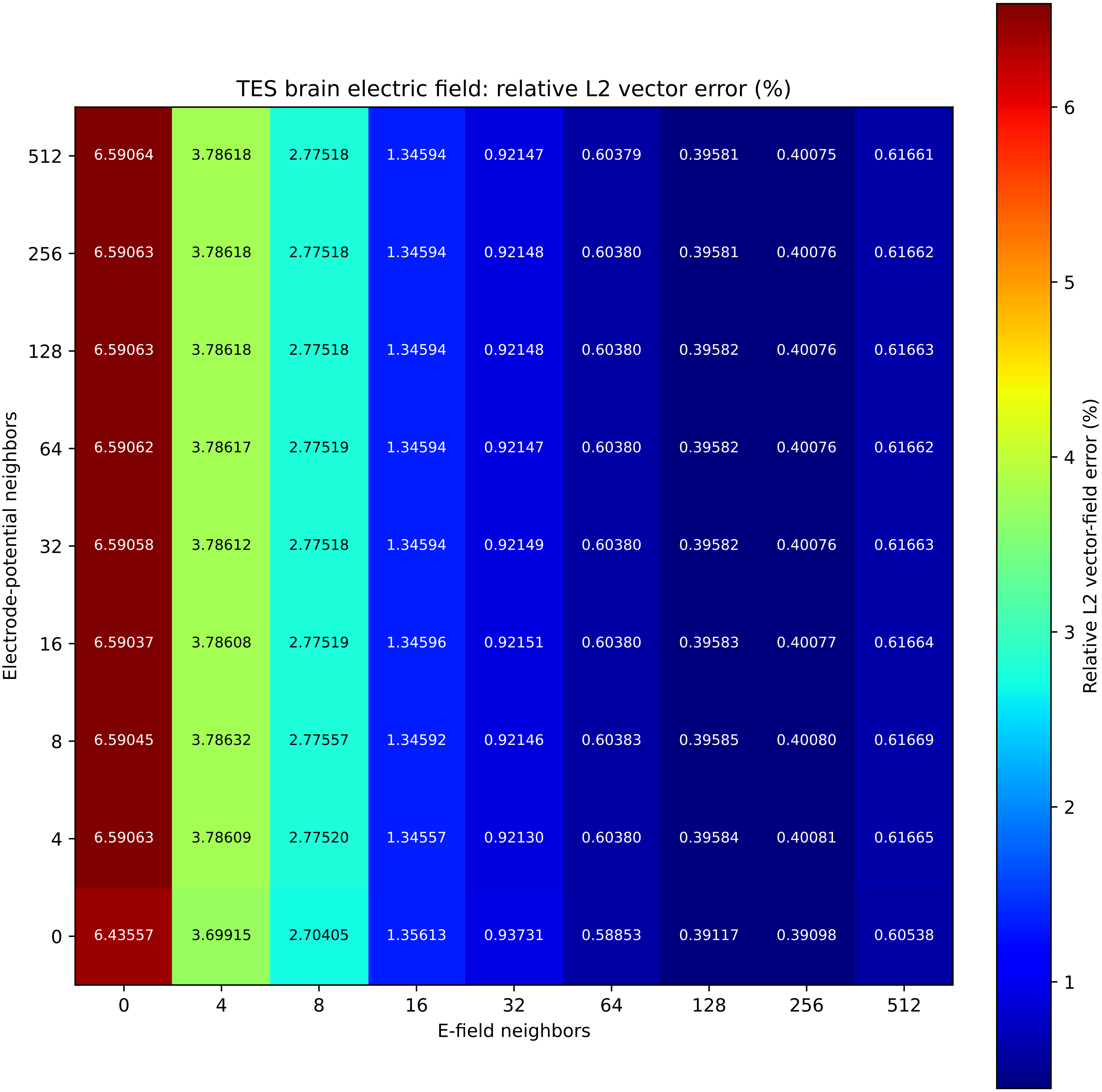


Relative L2 = $||\text{numerical} - \text{reference}|| / ||\text{reference}||$ over all field components and 1280 equally weighted brain locations. The reference uses numerical currents. Zero disables all near-field corrections, including self; positive counts include self. Cell values are percentages; small differences may not change the color visibly.

### Brain-field errors by radius
### 128 field / 128 potential neighbors

| Radius (mm) | Vector RMSE (V/m) | Reference RMS (V/m) | Relative L2 | Max error (V/m) |
|---|---|---|---|---|
| 2.0 | 0.005784 | 1.464 | 0.40% | 0.005792 |
| 8.0 | 0.005776 | 1.464 | 0.39% | 0.005971 |
| 14.0 | 0.005785 | 1.467 | 0.39% | 0.006437 |
| 20.0 | 0.005825 | 1.476 | 0.39% | 0.007667 |
| 23.0 | 0.005949 | 1.486 | 0.40% | 0.009826 |

Each radius has 256 equally weighted directions. Relative L2 uses the vector error norm divided by the conditional reference norm.

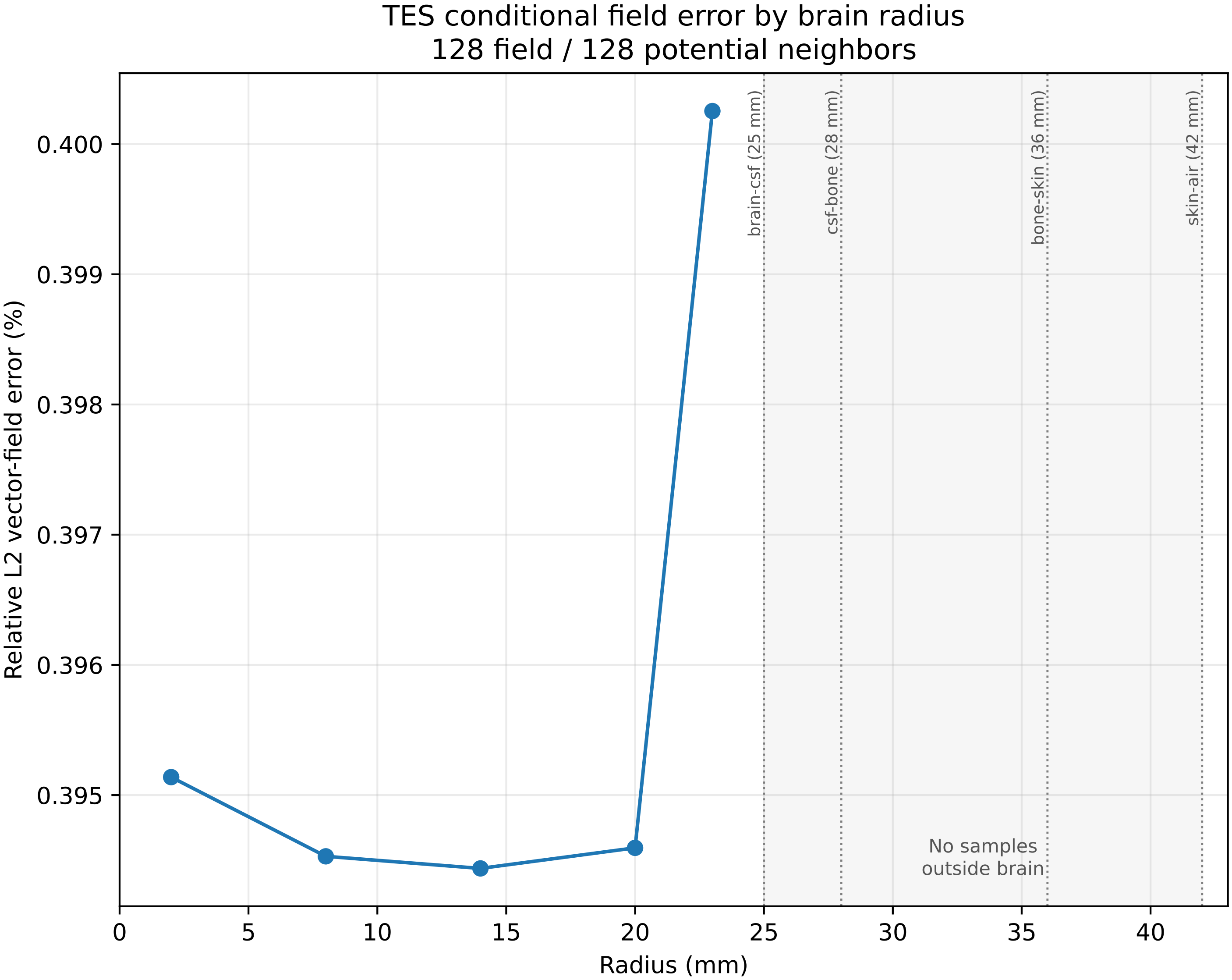

TES conditional field error by brain radius
128 field / 128 potential neighbors
Relative L2 vector-field error (%)
0.400
0.399
0.398
0.397
0.396
0.395
brain-csf (25 mm)
csf-bone (28 mm)
bone-skin (36 mm)
skin-air (42 mm)
No samples
outside brain
0
5
10
15
20
25
30
35
40
Radius (mm)

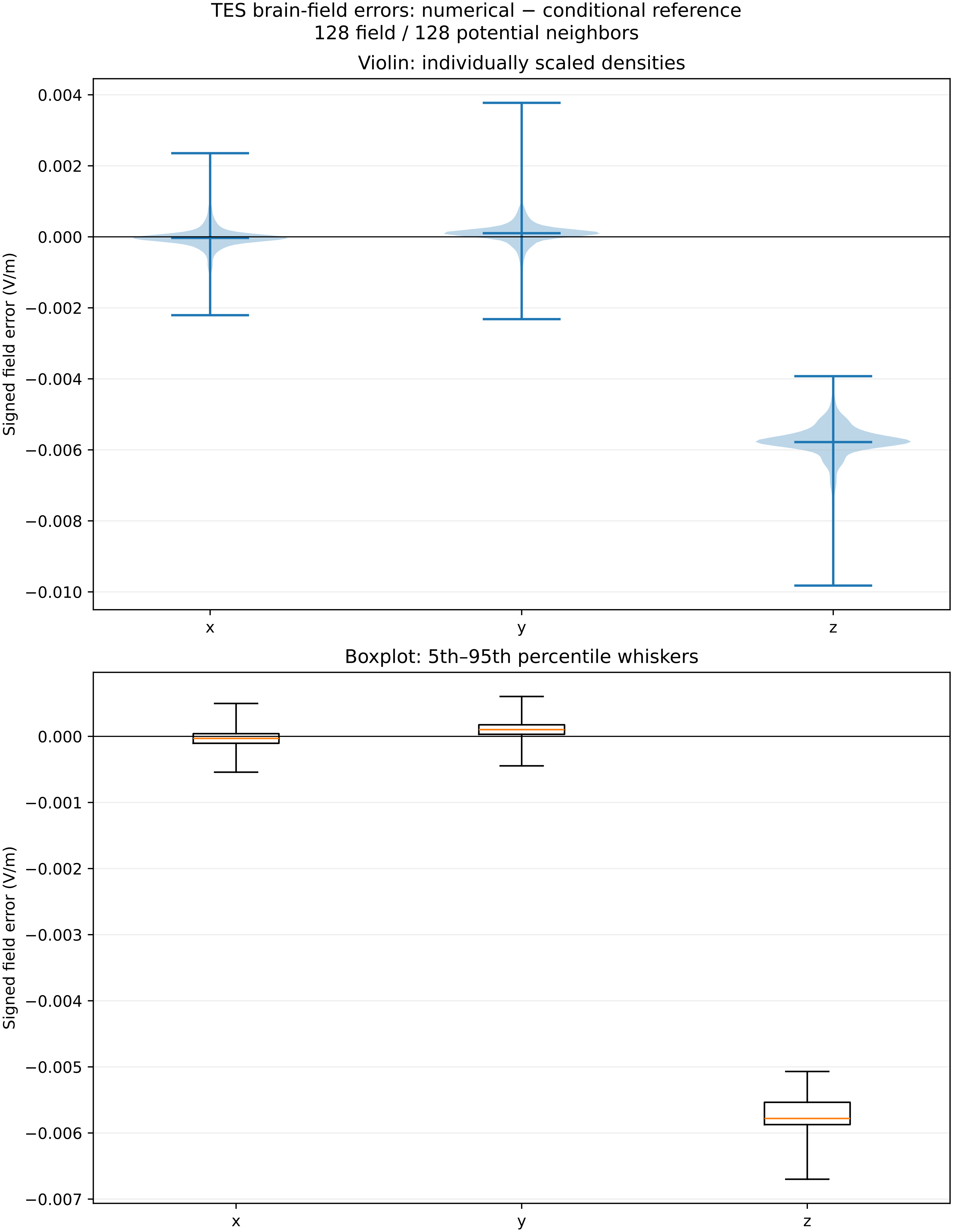

TES brain-field errors: numerical − conditional reference
128 field / 128 potential neighbors
Violin: individually scaled densities
Signed field error (V/m)
0.004
0.002
0.000
−0.002
−0.004
−0.006
−0.008
−0.010
x
y
z
Boxplot: 5th–95th percentile whiskers
Signed field error (V/m)
0.000
−0.001
−0.002
−0.003
−0.004
−0.005
−0.006
−0.007
x
y
z

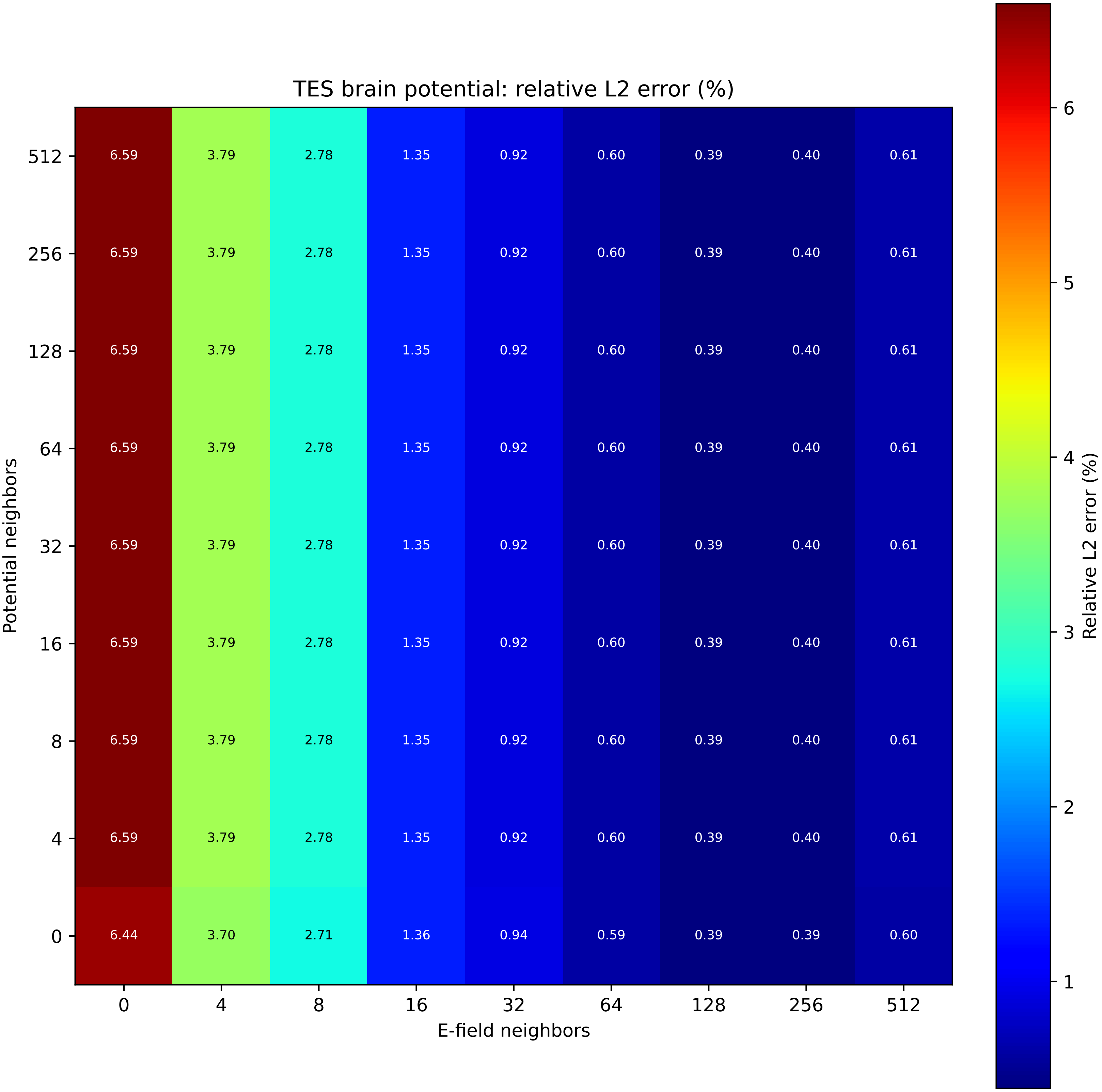


1,280 brain points, equal weight; potentials referenced to the origin.
Analytical reciprocity reference is conditional on numerical electrode currents.
Zero disables all near-field corrections, including self; positive counts include self.

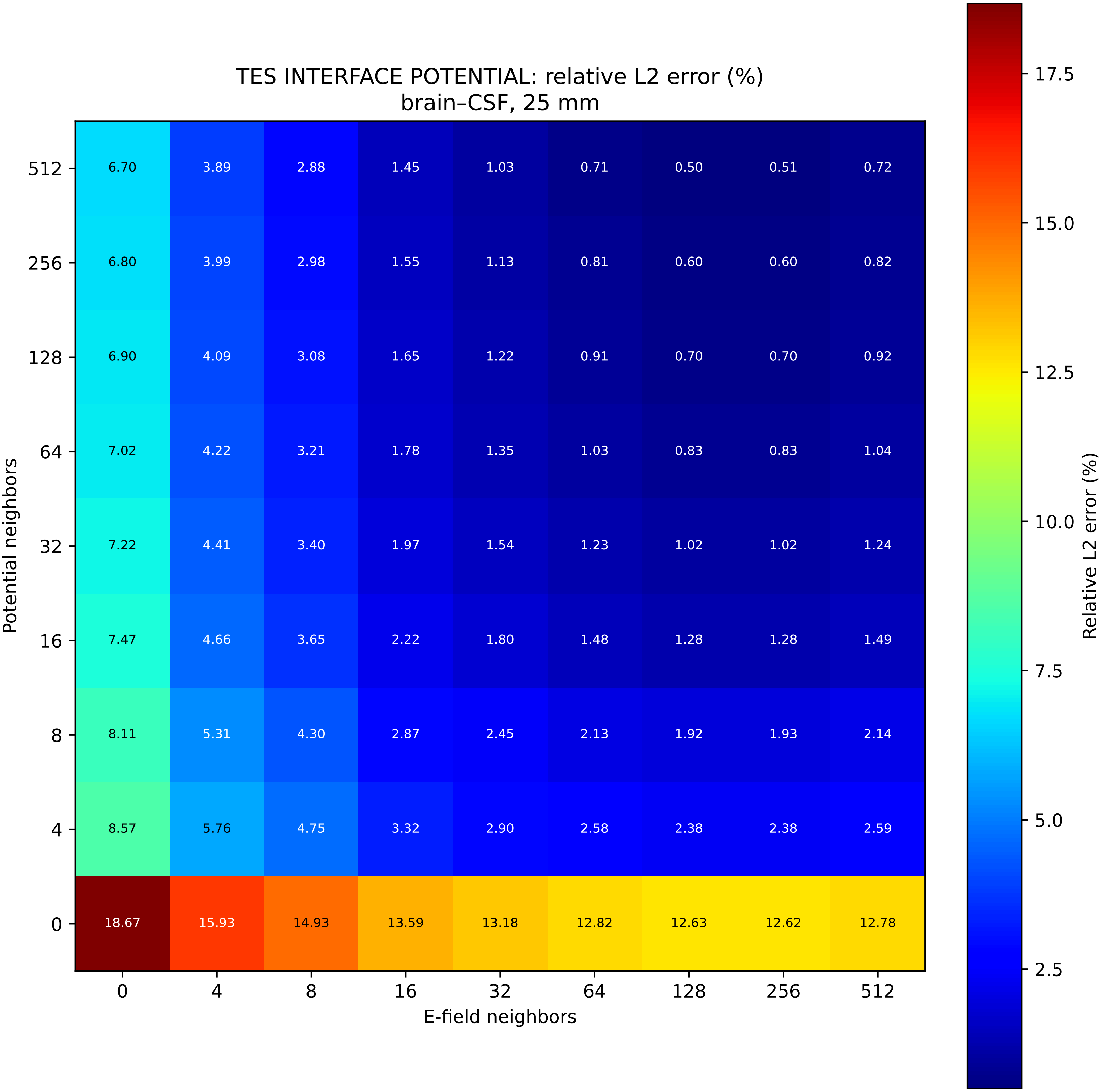


128 samples per interface; origin-referenced potentials.
Analytical reciprocity is conditional on numerical electrode currents;
potential neighbors apply to both the electrode solve and interface evaluation.
Facet-averaged correction vs analytical projected facet center.
Zero disables all near-field corrections, including self; positive counts include self.

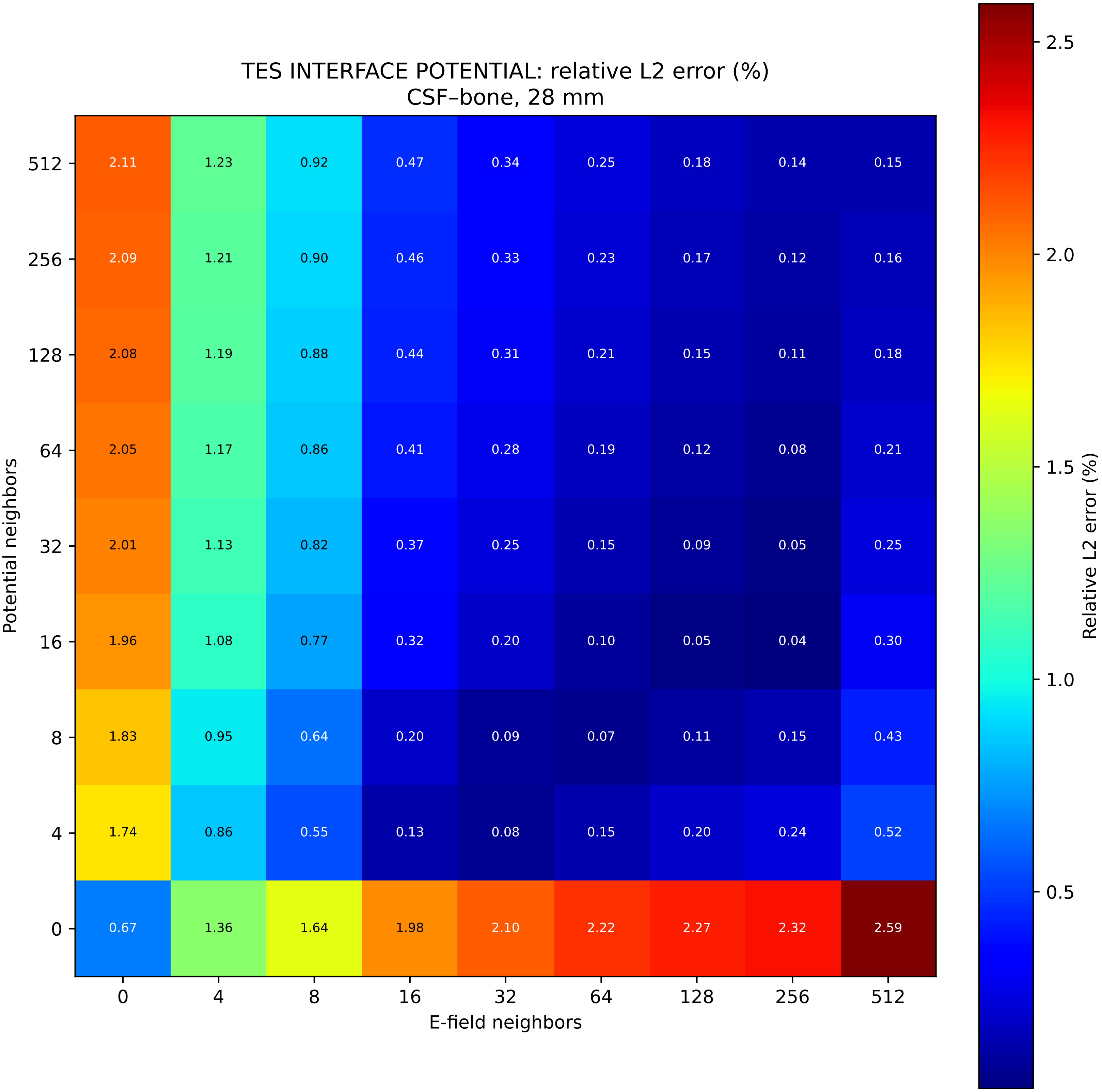


128 samples per interface; origin-referenced potentials.
Analytical reciprocity is conditional on numerical electrode currents;
potential neighbors apply to both the electrode solve and interface evaluation.
Facet-averaged correction vs analytical projected facet center.
Zero disables all near-field corrections, including self; positive counts include self.

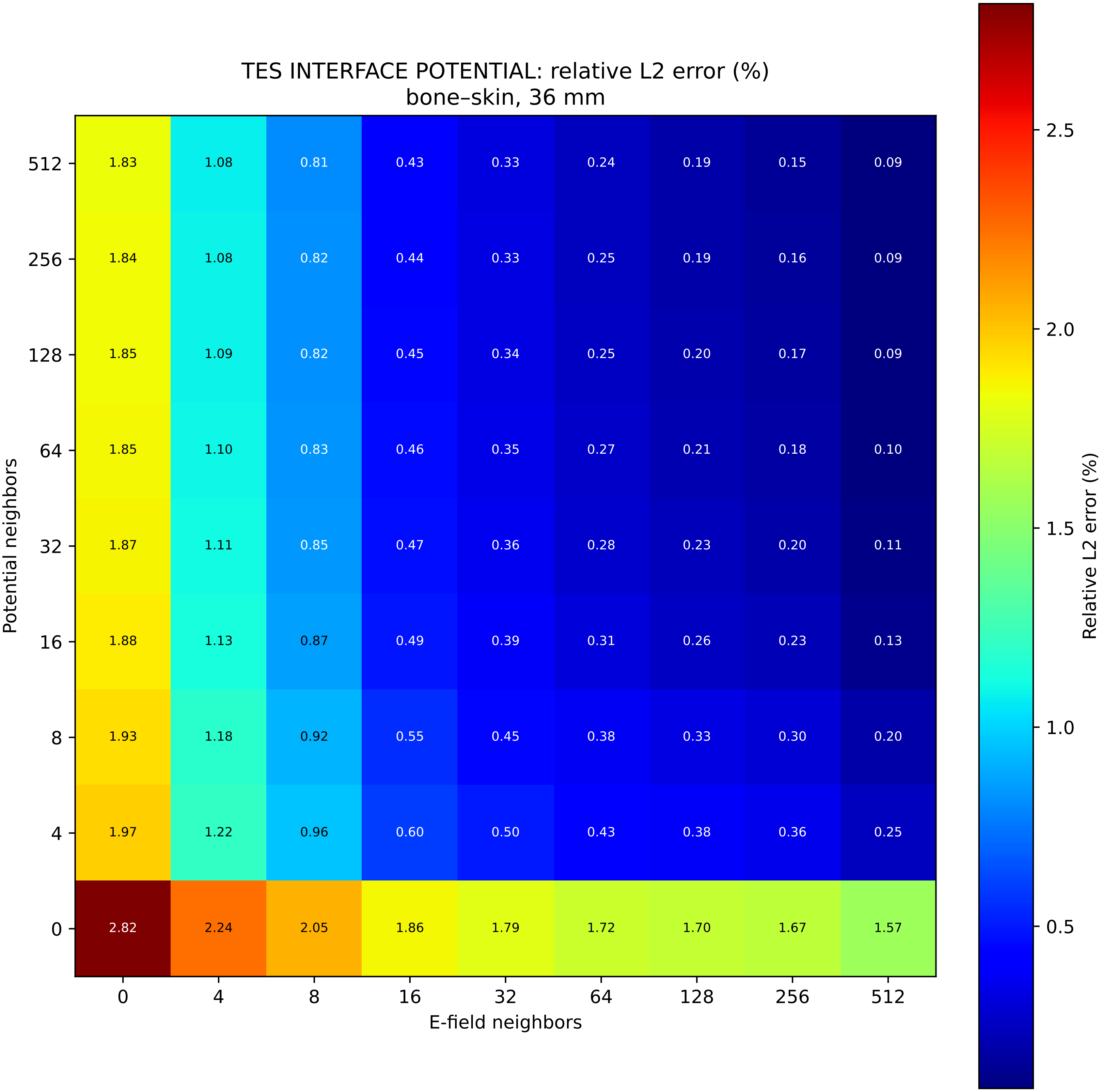


128 samples per interface; origin-referenced potentials.
Analytical reciprocity is conditional on numerical electrode currents;
potential neighbors apply to both the electrode solve and interface evaluation.
Facet-averaged correction vs analytical projected facet center.
Zero disables all near-field corrections, including self; positive counts include self.

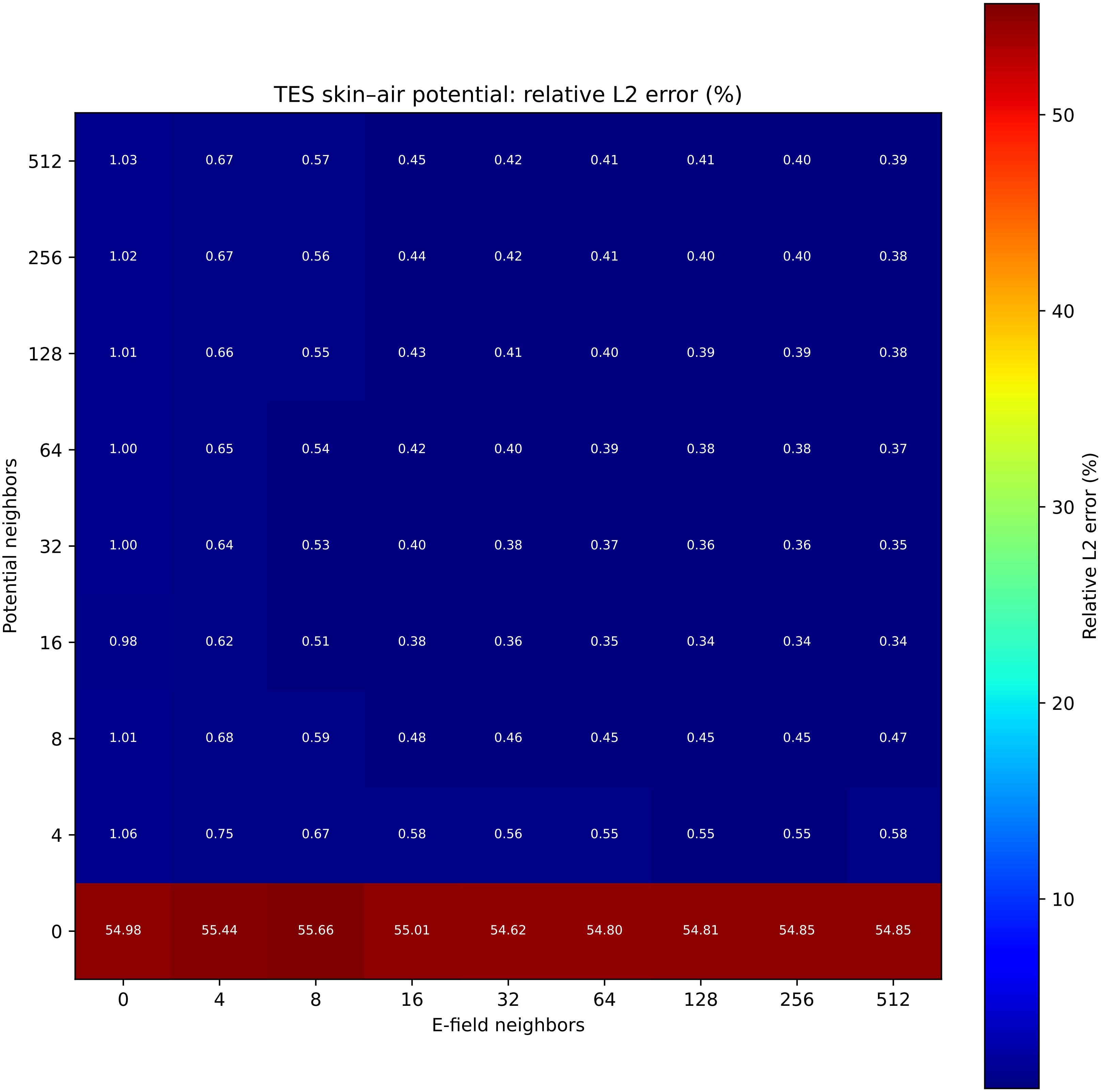


256 scalp facets include both electrode contacts; potentials use the origin gauge.
Analytical reference is conditional on numerical electrode currents;
electrode singularities use converged Duffy quadrature; mesh projection differs.
Zero disables all near-field corrections, including self; positive counts include self.

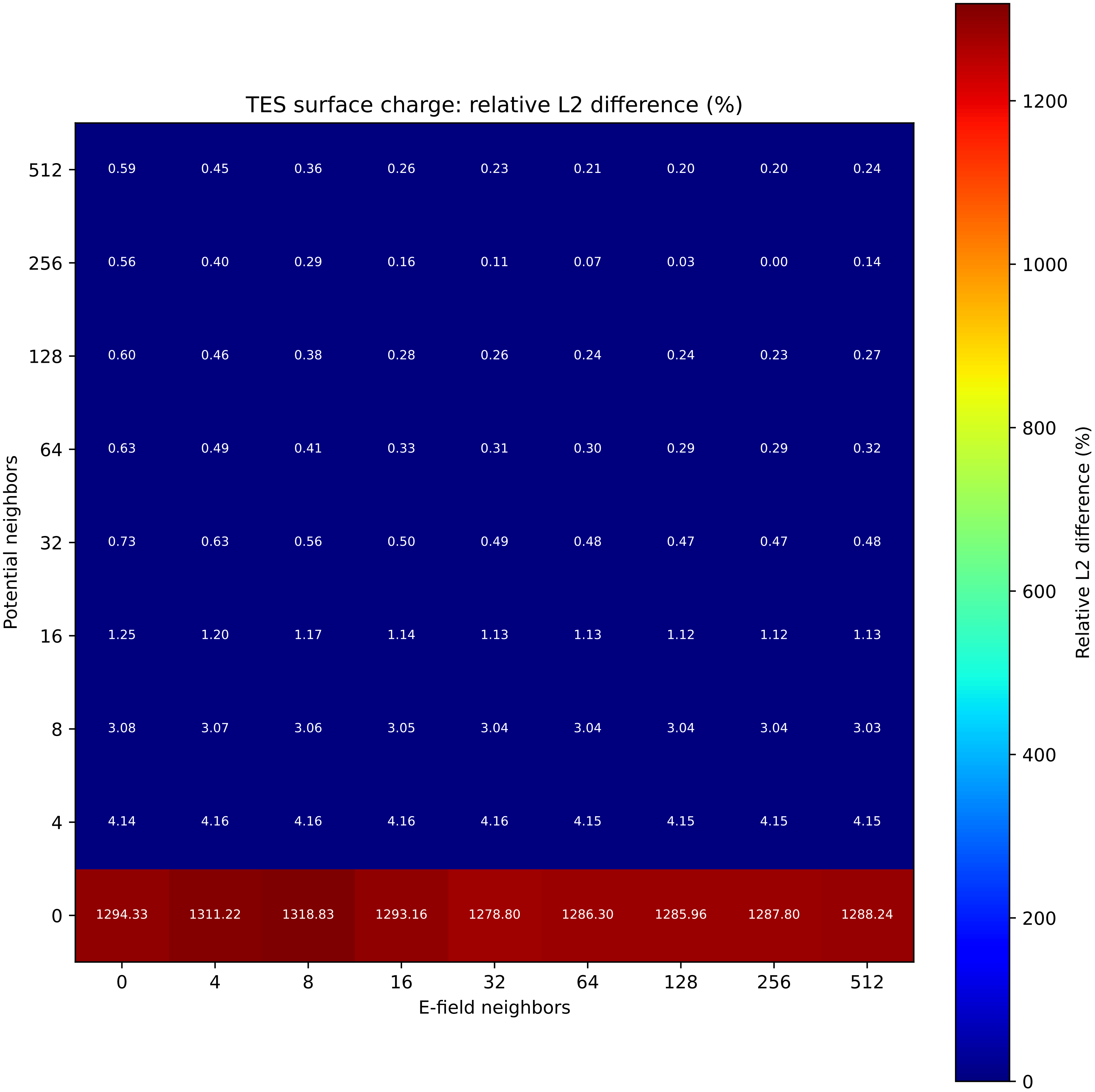


Area-weighted over all surface facets; reference is the 256/256 numerical solution.
This is a convergence comparison, not an absolute error.
Zero disables all near-field corrections, including self; positive counts include self.

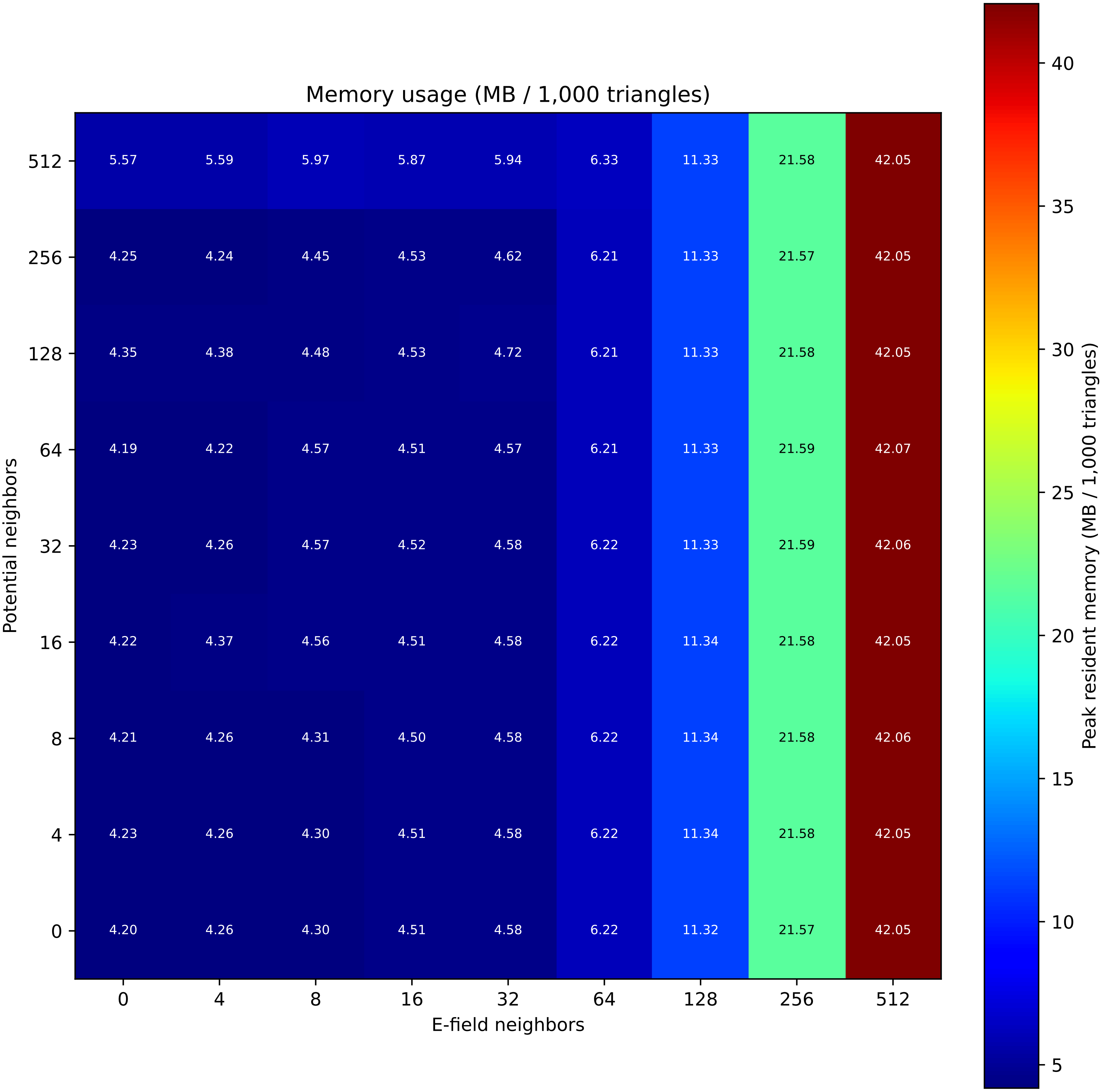


81 of 81 pairs measured; grey cells are not measured.
Single-process EEG sphere-study peak RSS, 327,680 triangles;
8 OpenMP threads, 1 BLAS thread; MB = $10^6$ bytes.
Not a direct measurement or guaranteed estimate of standard TES memory:
the TES workflow has additional matrices and allocations.
